# Organ-Specific Melanoma Adaptations Promote Immune Evasion and Reveal Site-Informed Therapeutic Strategies

**DOI:** 10.64898/2026.12.01.770320

**Authors:** Milad Ibrahim, Marija K. Simic, Dania Annuar, Irineu Illa-Bochaca, Erol C. Bayraktar, George Jour, Shi Qiu, Zorica Radic, Agrima Dutt, Erica B. Friedman, Richard L. Shapiro, Nicola Fabbri, Markus Schober, Kelly V. Ruggles, Eva Hernando, Iman Osman

## Abstract

Immunotherapy has transformed the treatment of metastatic melanoma, yet responses remain heterogeneous, even across metastatic sites within the same patient. How anatomical location shapes tumor biology and immune evasion remains poorly understood. Using spatial multi-omics profiling of 50 specimens from 43 melanoma patients, we identified conserved and site-specific adaptations across tumor, immune, stromal, and vascular compartments, with bone metastases harboring a distinctly immunosuppressive ecosystem. Melanoma cells in bone acquire an intermediate developmental state characterized by enhanced angiogenic signaling and diminished immune programs, accompanied by CD8^+^ T-cell exclusion and impaired cytotoxic activity. Endothelial cells in metastasis-bearing bones undergo coordinated remodeling toward angiogenic, immune-attenuated states and exhibit increased spatial proximity to melanoma cells, revealing a tumor-vascular axis associated with immune evasion. Targeting VEGFR remodeled the vasculature and enhanced anti-PD-1 therapeutic efficacy in syngeneic models of melanoma bone metastasis. Together, our findings reveal how anatomical context shapes multicellular ecosystems and identify site-specific therapeutic vulnerabilities in metastatic melanoma.

## Introduction

Metastasis is the leading cause of cancer-related mortality, yet the mechanisms that determine why tumor cells colonize specific distant organs remains unclear. Metastatic progression induces systemic changes in immune, vascular, and metabolic functions, accompanied by local remodeling of cellular ecosystems at primary and metastatic sites (*1*). Although the physical routes of dissemination, such as vascular and lymphatic drainage patterns, contribute to the distribution of metastases, they do not fully account for organotropism (*2, 3*). Since Paget proposed the “seed and soil” hypothesis, an extensive body of research has demonstrated that tumor-intrinsic factors (the seed) support survival and adaptation in distant tissues, while tumor-extrinsic factors—namely organ-specific niches (the soil)—are essential for successful colonization (*2, 4, 5*). Because organs differ markedly in cellular diversity and physiological properties, the distinct selective pressures that disseminated tumor cells must overcome may drive site-specific adaptation programs and interactions with host cells within the metastatic tumor microenvironment (TME) (*6, 7*). Defining how these shared and site-restricted mechanisms cooperate is essential for understanding metastatic tropism and identifying therapeutically targetable vulnerabilities.

Understanding the basis for organ-specific colonization is clinically pertinent, as patients with metastases are still treated largely according to the primary tumor of origin rather than the biology of the metastatic site. Although immune checkpoint inhibition (ICI) has transformed the standard treatment of advanced cancers, only a subset of patients achieves durable responses, and many relapse after an initial benefit (*6, 8*). Like metastatic colonization, resistance arises from both tumor-intrinsic genetic or epigenetic alterations and tumor-extrinsic factors, including immune-inhibitory signals and functional reprogramming of other cells within the TME, which together promote immune evasion (*8*).

Melanoma is among the most metastatic and highly mutated cancers, disseminating to lymph nodes, the lung, liver, brain, and bone. Currently, both targeted therapy and ICI are standard-of-care for metastatic disease. Site-specific outcomes in melanoma have been documented clinically. Responses to ICI differ by anatomical site of disease: patients with liver, brain, or bone metastases (BoMets) respond more poorly, exhibit reduced immune infiltration, and have shorter survival than those with lung or lymph node metastases (*9, 10*). At the genomic and transcriptomic levels, a study of multi-organ metastases from patients who acquired resistance to MAPK inhibitors and/or ICI identified shared genetic alterations suggesting cross-therapy resistance, and shed light on organ-specific metastatic signatures and immune landscapes (*11*).

Bone is a frequent site of metastasis in cancer, including melanoma, yet its microenvironment remains poorly characterized. The bone marrow is a distinct niche containing hematopoietic and stromal compartments, a rich vasculature, and a mineralized matrix (*10*). In other cancers, BoMets harbor an immunosuppressive microenvironment (*12, 13*), but whether similar features occur in melanoma is unknown. Studying the bone TME has been challenging, in part because of the lack of preclinical models that truly recapitulate the clinicopathological features of human melanoma BoMets, as well as technical challenges that hamper the molecular characterization of skeletal tissues.

In this study, we performed single-cell spatial transcriptomics on a cohort of 50 melanoma biospecimens from 43 patients with melanoma involving bone, lymph node, skin, lung, and other extraosseous sites, enabling a comprehensive characterization of cellular function and organization within the tumor microenvironment. We further performed whole-transcriptome spatial profiling of matched primary and metastatic tumors from seven patients, including four with BoMets and three with lung metastases, and validated our findings using multiplex immunofluorescence (IF). Melanoma metastases displayed both conserved and site-specific adaptations, with BoMets exhibiting a distinctly immunosuppressive niche characterized by CD8^+^ T-cell exclusion and vascular dysfunction. Endothelial cells were positioned closer to melanoma cells in bone, where they acquired an angiogenic, immune-attenuated state. Using novel syngeneic models of melanoma BoMets, we demonstrated that VEGFR inhibition selectively sensitized BoMets to anti–PD-1 therapy. Together, our findings identify site-specific contributors of immune suppression in melanoma and support the development of organ-informed therapeutic strategies for metastatic disease.

## Results

### Metastatic melanomas display both pan-site and site-specific tumor and microenvironmental cell composition and transcriptional programs

To characterize the cellular and molecular adaptations associated with melanoma metastases, we performed spatial transcriptomics (10x Xenium) on 54 melanoma samples isolated from 43 patients **(Figure 1A, Table S1)**. After rigorous quality control, data integration and normalization, we retained 1,174,586 cells from 50 samples. The final cohort comprised 12 BoMets, 17 lymph nodes (LN), 13 skin samples (8 primary and 5 skin metastases) and 8 extra-skeletal metastases. Leiden clustering distinguished melanoma cells from B cells, CD8^+^ T cells, endothelial cells (ECs), plasma cells, epithelial cells, and other stromal cell types **(Figure 1B)**, which were annotated based on their expression of lineage-defining marker genes **(Figure 1C)**. Major cell types were comparably observed across all metastatic sites **(Figure 1D, S1A)**.

**Figure 1.**
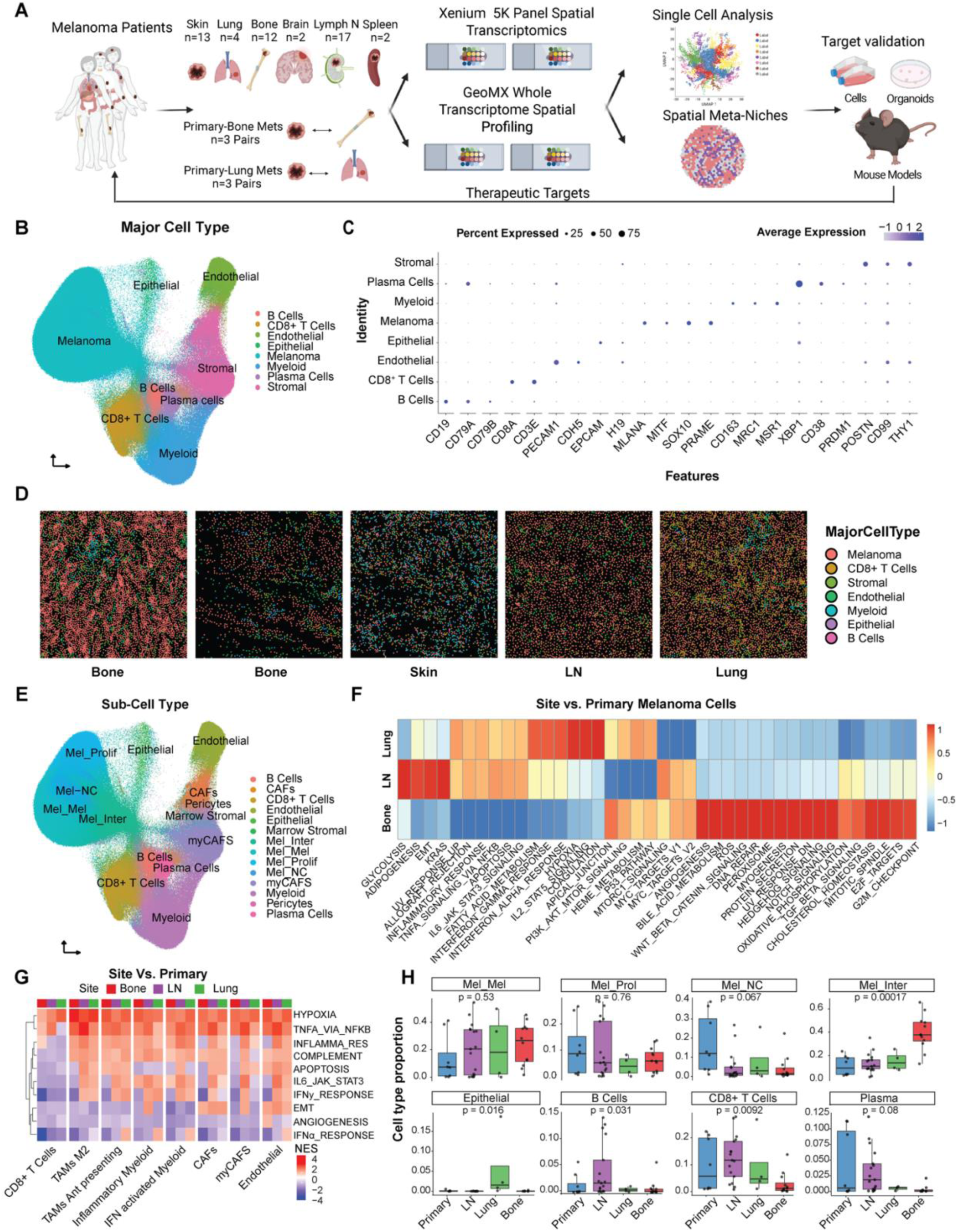
Melanoma metastases exhibit site-specific transcriptional adaptations. **(A)** Schematic representation of the study workflow, including spatial transcriptomic and multiplex immunofluorescence profiling of 50 melanoma tumors from 43 patients, GeoMx analysis of matched primary tumors and bone or lung metastases, and subsequent validation of therapeutic targets in preclinical mouse models. **(B)** Uniform manifold approximation and projection (UMAP) plot of major cell types identified in the Xenium dataset. **(C)** Dot plot showing canonical marker genes for each cell type identified in (B). **(D)** Representative Xenium field of view (FOV) showing the major cell types in melanoma metastasis samples across metastatic sites. **(E)** UMAP plot of lineage subtypes identified in the Xenium dataset. **(F)** Heatmap of transcriptional pathways enriched or depleted in bone, lymph node (LN), and lung metastases relative to primary melanoma. **(G)** Heatmap showing pathway enrichment across major cell types from different metastatic sites relative to primary melanoma. **(H)** Box plots with individual data points showing the proportion of each cell subtype among the total number of cells in primary melanoma and LN, lung and bone metastases. P-values were calculated using Kruskal-Wallis test.

To identify site-specific tumor adaptations, we subclustered the dataset into 10 sub-cell types and 4 melanoma cell states **(Figure 1E)**. We next compared melanoma cells from LN metastases (n = 17 samples from 13 patients), BoMets (n = 12 samples from 12 patients), and lung metastases (n = 4 samples from 4 patients) with those from primary melanomas (n = 8 samples from 7 patients). Differential expression analysis revealed that melanoma cells acquire both shared metastatic programs and distinct, site-specific transcriptional programs depending on the anatomical site of metastasis **(Figure 1F)**. As expected, interferon (IFN)-alpha and IFN-gamma responses, apoptosis, and IL6/JAK/STAT signaling were enriched in melanoma cells in the lung and LN. In contrast, angiogenesis, reactive oxygen species (ROS), oxidative phosphorylation, and TGF-β signaling were preferentially induced in BoMets.

To test whether these site-specific adaptations were restricted to tumor cells or involved broader tumor-stromal-immune ecosystems, we next compared transcriptional programs across major cell types at different metastatic sites **(Figure 1G)**. This analysis revealed that some pathways, such as hypoxia, were shared across metastatic sites, suggesting common transcriptional metastatic adaptations. In contrast, other transcriptional programs show more site-specific enrichments. For example, BoMets show stronger enrichment of angiogenesis programs in ECs and depleted inflammatory programs across multiple cellular compartments. Lung metastases were enriched for IFN-α responses, particularly within antigen presenting, IFN-activated and inflammatory myeloid cells, whereas LN metastases display increased EMT-related transcriptional programs in CAFs and inflammatory myeloid cells.

In addition to site-specific transcriptional enrichment, we asked whether cellular composition differed across metastatic sites. Quantification of melanoma cell states and cell types revealed site-based differences **(Figure 1H, S1b)**. The intermediate melanoma (Mel-Inter) state, defined by concomitant expression of melanocytic and neural crest markers, was significantly enriched in BoMets, whereas the neural crest-like (Mel-NC) state was more frequent in primary melanomas. Melanocytic (Mel-Mel) and proliferative melanoma (Mel-Prol) states showed similar distributions across sites. As expected, epithelial cells were relatively enriched in lung metastases, and B cells were increased in LN metastases. In contrast, CD8^+^ T cells were reduced in BoMets compared with primary melanoma and LN metastases.

Together, these findings demonstrate that melanoma metastases are shaped by both shared metastatic programs and site-specific tumor and microenvironmental adaptations, with BoMets displaying a distinct transcriptional and cellular ecosystem characterized by increased angiogenesis and decreased CD8^+^ T-cell infiltration.

### Immune cell states are remodeled in a site-specific manner across melanoma metastases

To further investigate differences in immune responses across metastatic sites, we separated the T-cell and myeloid compartments for sub-clustering and further analysis. T cells were classified into eight transcriptional states based on lineage- and state-defining marker expression **(Figure 2A-B)**. Stem-like T cells were defined by expression of *TCF7, LEF1, SELL*, and *CXCR4*; CD8 effector T cells by cytotoxic/effector markers including *GZMA, GZMB, GZMH*, and *PRF1*; and proliferative CD8^+^ T cells by *MKI67, TOP2A, RRM2*, and *BIRC5*. IFN-response T cells were characterized by expression of IFN-stimulated genes including *IFIT1*, *IFIT2*, *IFIT3*, and *MX1*, whereas CXCL9-high T cells were distinguished by *CXCL9* and *CXCL10* expression. Regulatory T cells (Tregs) were identified by *FOXP3, CTLA4, IL2RA*, and *IKZF2*; NK-like T cells by *TRDC, KLRD1, KLRF1*, and *NCR1*; and stress-response T cells by elevated expression of heat-shock/stress-response genes including *HSPA6, BAG3, HSPD1*, and *DNAJA1*. The abundance of these T-cell states varied by anatomical site **(Figure 2C-D)**. Notably, proliferative CD8^+^ T cells were enriched in LN metastases, whereas IFN-response and NK-like T cells were enriched in primary skin melanomas relative to metastatic sites. BoMets were enriched in stress-response T cells and depleted of proliferative CD8^+^, IFN-response, and NK-like T cells (**Figure 2D)**.

**Figure 2.**
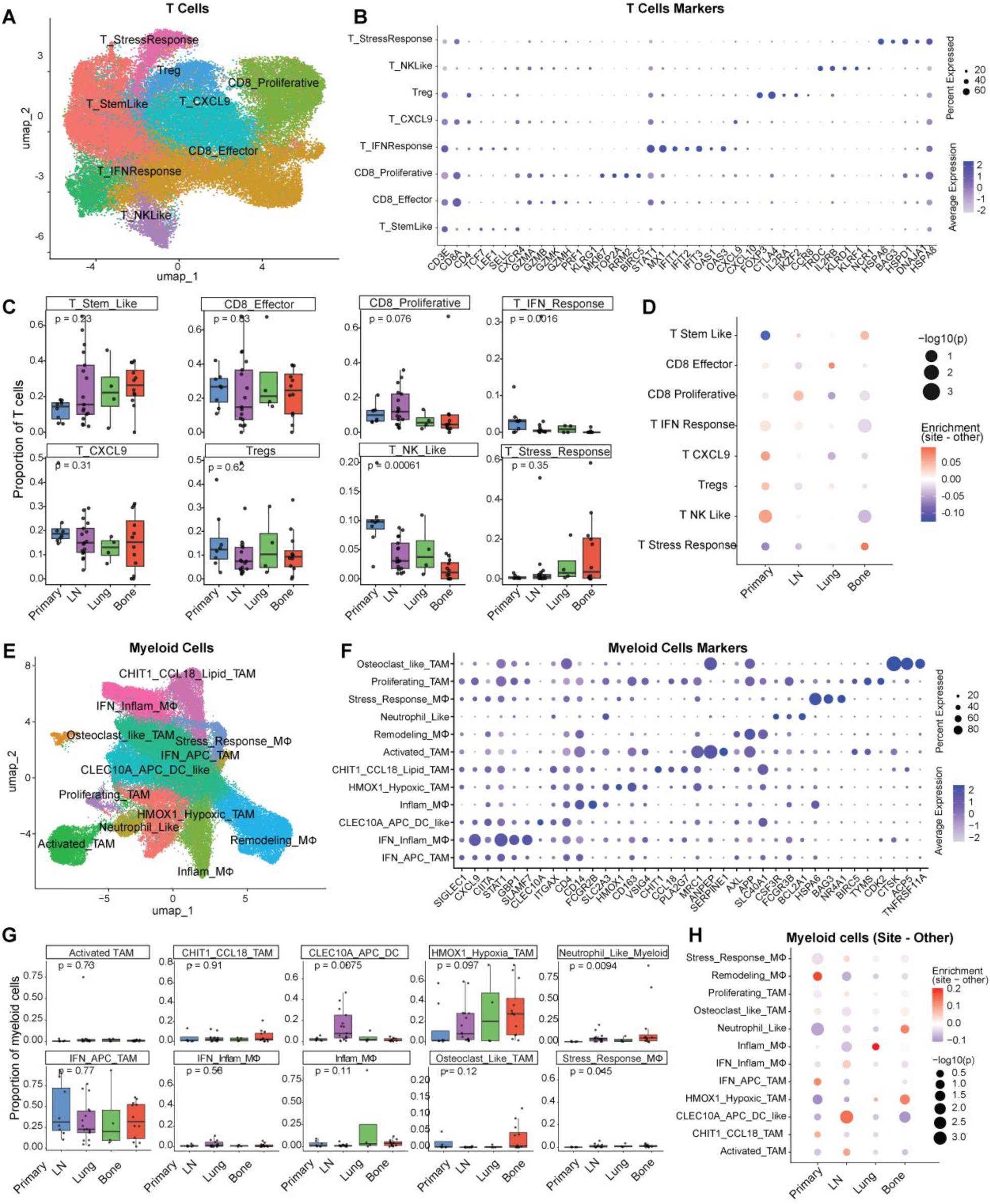
Site-specific remodeling of melanoma-associated immune cells. **(A)** Uniform manifold approximation and projection (UMAP) plot of cell types identified within the T-cell population. **(B)** Dot plot showing canonical marker genes for each cell type identified in (A). **(C)** Bar plots and individual data points showing the fraction of each T cell subtype among total T cells in primary melanoma and LN, lung and bone metastases. P-values were calculated using Kruskal-wallis test. **(D)** Dot plot showing enrichment of T-cell subtypes in primary, LN, lung or bone metastases relative to other sites. Color indicates enrichment, and dot size represents -log10 p value. **(E)** Uniform manifold approximation and projection (UMAP) plot of cell types identified within the myeloid cell population. **(F)** Dot plot showing canonical marker genes for each cell type identified in (E). **(G)** Bar plots and individual data points showing the fraction of each myeloid cell subtype among total myeloid cells in primary melanoma and LN, lung and bone metastases. P-values were calculated using Kruskal-Wallis test. **(H)** Dot plot showing enrichment of myeloid cells subtypes in primary, LN, lung, or bone metastases relative to other sites. Color indicates enrichment, and dot size represents -log10 p value.

Similarly, myeloid cells were subclustered into distinct macrophage/tumor-associated macrophage (TAM), APC/DC-like, and neutrophil-like transcriptional states **(Figure 2E)**. These included IFN/APC TAMs characterized by *SIGLEC1, CXCL9*, and *CIITA* (*14*); IFN-inflammatory macrophages expressing *STAT1, GBP1*, and *SLAMF7*; inflammatory macrophages expressing *CD14, FCGR2B*, and *SLC2A3*; CLEC10A^+^ APC/DC-like cells expressing *CLEC10A, ITGAX*, and *CIITA* (*15*); HMOX1^+^ hypoxic TAMs characterized by *HMOX1*, *CD163*, and *VSIG4* (*16*); CHIT1/CCL18 lipid-associated TAMs expressing *CHIT1*, *CCL18*, and *PLA2G7* (*17*); activated TAMs expressing *MRC1*, *ANPEP*, and *SERPINE1*; remodeling macrophages characterized by *AXL*, *APP*, and *SLC40A1*; stress-response macrophages expressing *HSPA6*, *BAG3*, and *NR4A1* (*18*); proliferating TAMs expressing *BIRC5*, *TYMS*, and *CDK2*; osteoclast-like TAMs expressing *CTSK*, *ACP5*, and *TNFRSF11A* (*19*); and neutrophil-like myeloid cells characterized by *CSF3R*, *FCGR3B*, and *BCL2A1* (**Figure 2F).** The abundance of myeloid states varied across anatomical sites **(Figure 2G-H)**. Significant overall differences were observed for CLEC10A^+^ APC/DC-like cells, neutrophil-like myeloid cells, and stress-response macrophages. Site-versus-all-other-sites comparisons further revealed enrichment of CLEC10A^+^ APC/DC-like cells in LN metastases, inflammatory macrophages in lung metastases, and neutrophil-like myeloid cells and HMOX1^+^ hypoxic TAMs in BoMets. Remodeling macrophages were relatively enriched in primary melanomas, whereas osteoclast-like TAMs showed a trend toward increased abundance in BoMets.

Together, these findings indicate that both the T-cell and myeloid compartments are remodeled in a site-specific manner during melanoma metastasis. BoMets were characterized by enrichment of dysfunctional stress-response T cells, a stress-adapted T-cell state previously associated with resistance to immune-checkpoint blockade(*20*), together with a myeloid landscape enriched for HMOX1^+^ hypoxic TAMs, which have been linked to suppression of antitumor immunity and the establishment of an immunosuppressive, pro-metastatic microenvironment (*21*). These coordinated lymphoid and myeloid changes suggest that BoMets harbor a particularly stress-adapted and immunosuppressive immune ecosystem that may contribute to impaired antitumor immunity and therapeutic resistance.

### Bone-metastatic melanoma cells express immunosuppressive transcriptional programs associated with CD8^+^ T-cell dysfunction

Given the immunosuppressive microenvironment observed in BoMets, we next investigated whether bone-specific melanoma programs contribute to shaping this phenotype. To this end, we included all profiled samples and grouped them as BoMets versus all other samples, confirming a significant reduction in CD8^+^ T cells in BoMets compared with all other anatomical sites combined (**Figure S2**). We then focused on the intermediate melanoma state, which was significantly enriched in BoMets (**Figures 1H, S2**), and compared its transcriptional program in BoMets with that in other anatomical sites. Pathway analysis revealed that intermediate melanoma cells from BoMets were enriched for neural differentiation programs and vasoconstriction. Conversely, these cells were depleted for immune-related programs, including immune effector processes, T-cell-mediated immunity, NK cell-mediated cytotoxicity, B-cell activation, and chemokine production, suggesting that this melanoma state may contribute to the immunosuppressive microenvironment observed in BoMets **(Figure 3A)**. Consistent with this finding, WNT signaling-related genes were upregulated, whereas chemokine expression was reduced in intermediate melanoma cells from BoMets compared to those from other sites **(Figure 3B)**. To determine whether these immune-depleted transcriptional programs were associated with reduced T-cell functional states, we compared signature scores for different T-cell programs in BoMets versus other sites. This analysis revealed that proliferation, memory, IFN-response, and tissue-resident T-cell signatures were significantly depleted in BoMets **(Figure 3C)**, supporting the presence of a diminished T-cell activity state within the bone-metastatic microenvironment.

**Figure 3.**
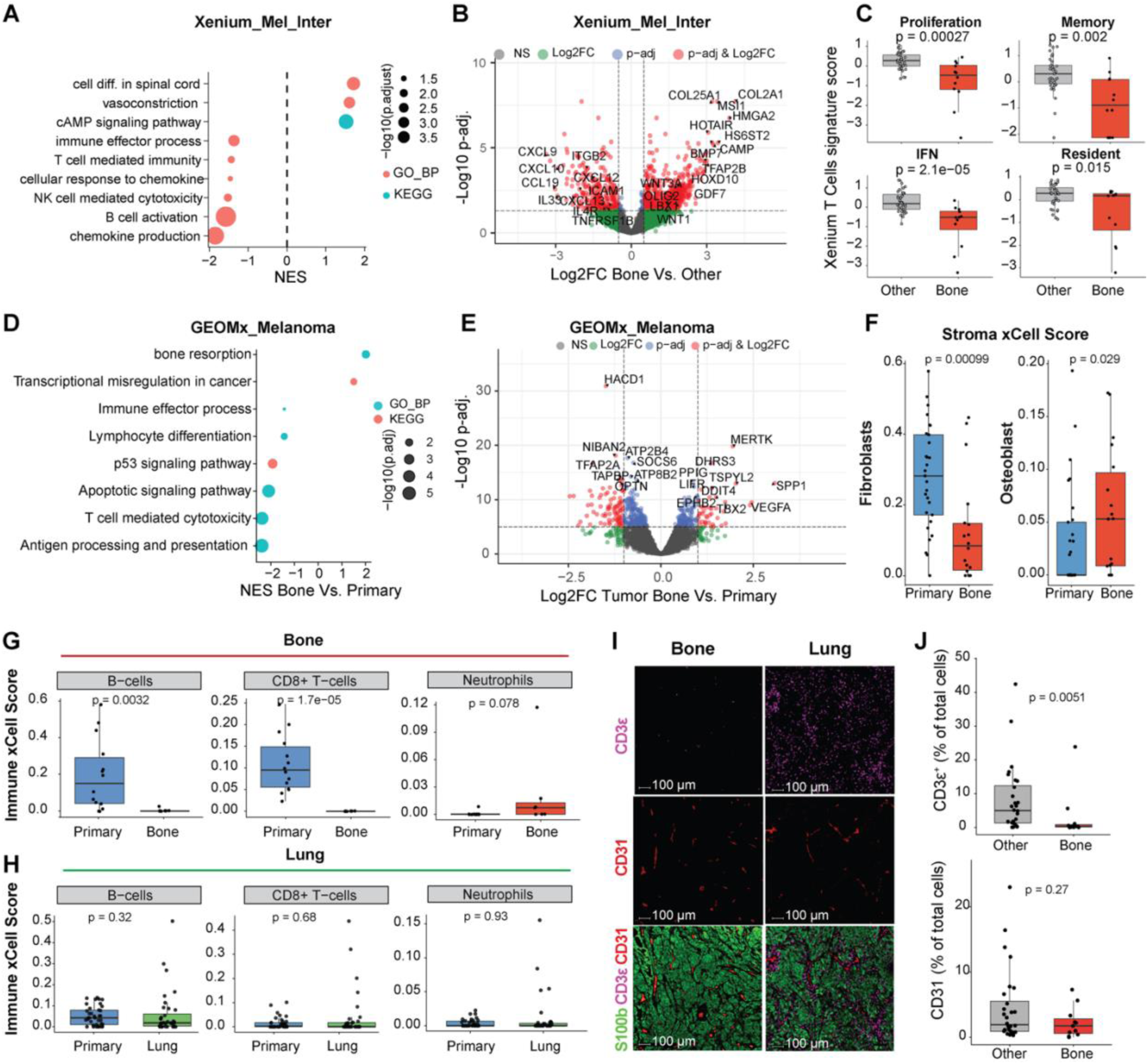
Bone metastases are characterized by an immune deprived microenvironment relative to primary melanoma. **(A)** Pathway analysis showing pathways enriched or depleted specifically in Xenium-identified melanoma-intermediate cells from bone metastases. **(B)** Volcano plot showing differentially expressed genes in Xenium-identified melanoma-intermediate cells from bone metastases relative to those from other metastatic sites. **(C)** Box plots with individual data points showing Xenium-derived T-cell immune signature scores based on gene expression in BoMet relative to other sites. P-values were calculated using the Wilcoxon test. **(D)** GO biological process and Kyoto Encyclopedia of Genes and Genomes (KEGG) pathway analyses of GeoMx-identified tumor cells in BoMet relative to primary melanoma. **(E)** Volcano plot showing differentially expressed genes in BoMet relative to primary melanoma. **(F)** Box plots and individual data points showing the stromal compartment, as delineated by xCell in GeoMx data, with decreased fibroblast and increased osteoblast abundance in BoMets relative to primary melanoma. P-values were calculated using the Wilcoxon test. **(G-H)** Box plots with individual data points showing the immune microenvironment, as delineated by xCell in GeoMx data, in BoMets relative to matched primary tumors (G) or in lung metastases compared to matched primary tumors (H). P-values were calculated using the Wilcoxon test. **(I)** Representative images showing tumor-infiltrating CD3ε- or CD31 cells in BoMets compared with those at other sites. **(J)** Box plots with individual data points showing the number of CD3ε- or CD31-positive cells per total number of cells for each patient (n= 11 Bone metastases, 29 other sites) shown in (i). P-values were calculated using the Wilcoxon test.

To validate these findings in an independent cohort, we performed spatial transcriptomic profiling of patient-matched primary tumors and BoMet specimens using NanoString GeoMX Digital Spatial Profiling. This approach enabled whole-transcriptome analysis across 63 tumor (S100^+^, CD45-), 21 immune (S100-, CD45^+^) and 47 stromal (S100-, CD45-) regions of interest (ROIs), allowing compartment-specific characterization of the metastatic tumor microenvironment.

Differential expression analysis of tumor ROIs revealed a profound transcriptional reprogramming in BoMet melanoma cells relative to matched primary tumors. Bone lesions were enriched for programs associated with positive regulation of bone resorption and transcriptional mis-regulation, whereas pathways linked to immune effector function, antigen presentation, T-cell-mediated cytotoxicity, p53 signaling and apoptosis were suppressed in BoMet **(Figure 3D)**. Among the differentially expressed genes, we identified *MERTK* (*22*)*, SPP1* (*23*)*, VEGFA* (*24*) and *LIFR* (*25*) as significantly upregulated in melanoma cells from BoMets compared with primary tumor cells **(Figure 3E).** Together, these findings suggest that melanoma BoMets acquire a transcriptional state marked by immune suppression and enhanced survival-associated programs.

To test the immune microenvironment differences between BoMets and matched primary tumors, we first deconvolved the stromal and immune compartments using xCells (*26*). As expected, this analysis identified increased fibroblasts enrichment in primary melanomas and higher osteoblast signatures in the BoMet stroma **(Figure 3F)**. Moreover, mast cells were significantly enriched in primary melanomas, reflecting the skin-associated immune microenvironment (**Figure S3A**). Consistent with our Xenium findings (**Figure 1H, S2**), B cells and CD8^+^ T were markedly depleted in BoMets, paralleling the suppression of T cell and immune effector programs identified in the tumor compartment **(Figure 3G)**.

The immunosuppressed T cell microenvironment observed in BoMet could reflect either a general feature of melanoma metastasis or a BoMets–specific adaptation. To distinguish between these possibilities, we applied the same spatial profiling approach to patient-matched primary melanoma and lung metastases. Similar to BoMets, lung metastases contained fewer mast cells relative to primary tumors **(Figure S3B)**. Unlike BoMets, however, lung metastases did not exhibit CD8⁺ T cells depletion relative to matched primary tumors **(Figure 3H)**, indicating that the loss of CD8⁺ T-cell infiltration is a BoMet-specific feature rather than a general characteristic of metastatic progression. Moreover, CD8⁺ T cells in BoMet showed reduced expression of cytotoxicity, exhaustion, and a trend to reduced IFN response markers compared with matched primary tumors **(Figure S3C)**, indicating a functionally suppressed T-cell state within the bone-metastatic microenvironment. In contrast, lung metastases exhibited comparable cytotoxic, exhaustion, and IFN-response scores relative to primary melanomas **(Figure S3D)**, further supporting T cell suppression as a BoMet-specific feature.

To validate these findings, we performed multiplex IF on our cohort of 54 melanoma samples. This analysis revealed decreased CD3ε^+^ T-cell abundance in BoMets compared with other sites, whereas no significant differences were observed in CD31^+^ endothelial cells (**Figure 3I–J**).

Together, these findings from two independent melanoma patient cohorts, two orthogonal spatial transcriptomic platforms, and complementary multiplex-IF analyses indicate that BoMets acquire distinct tumor-intrinsic transcriptional programs associated with reduced chemokine expression, CD8^+^ T-cell depletion, and diminished T-cell functional states, defining bone as a markedly immunosuppressive metastatic niche.

### Melanoma bone metastases are enriched in peri-vascular immune-depleted cellular neighborhoods

To investigate the spatial organization of the BoMet microenvironment, we applied our established computational pipeline (*27, 28*) to retrieve cell centroids from Xenium spatial transcriptomic data and characterize the cellular composition of each neighborhood within a 40 µm radius using a fast radius-based nearest-neighbor search (frNN). Using k-means clustering, we identified 24 recurrent meta-niches (MNs), representing spatial cellular neighborhood patterns shared across independent melanoma tissue samples. All 24 MNs were detected across multiple patients, indicating that these recurrent spatial neighborhood patterns are broadly represented across the melanoma cohort (**Figure 4A**). Analysis of their cellular composition revealed that individual cell types contributed to multiple MNs (**Figure 4B**). Based on their dominant cellular constituents, we classified MNs into four broad biological categories: tumor-rich, immune-rich, myeloid-rich, and vascular–stromal niches (**Figure 4C**).

**Figure 4.**
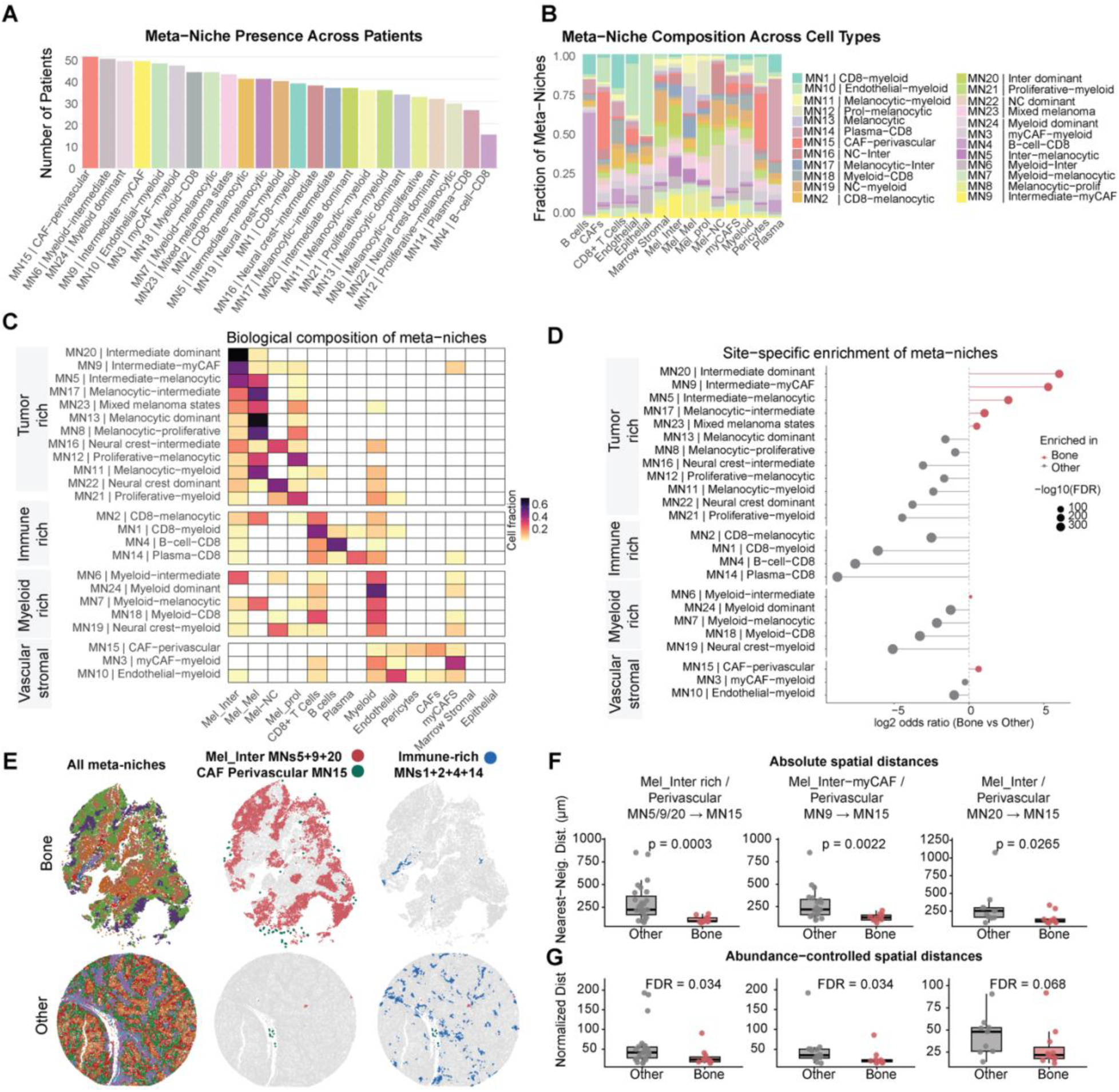
Bone metastases are enriched for perivascular and depleted of immune-rich meta-niches. **(A)** Bar plot showing the number of patients in whom each of the 24 identified meta-niches (MNs) was present, annotated according to biological composition. **(B)** Stacked bar plot showing the relative contribution of each MN to neighborhood composition profiles across individual cell types. **(C)** Heatmap showing the cellular composition of the 24 MN, grouped into tumor-rich, immune-rich, myeloid-rich, and vascular–stromal categories. Cell fractions below 5% are omitted for visualization. **(D)** Dot plot showing MN enrichment in bone metastases relative to other metastatic sites, expressed as log2 odds ratios calculated using Fisher’s exact tests. Dot size represents statistical significance (−log10 FDR). Red indicates enrichment in BoMets, whereas gray indicates enrichment at other sites. **(E)** Representative Field of View (FOV) images of bone or other site tissue highlighting all MNs (left), intermediate melanoma and perivascular MNs (middle) or immune rich MNs (right). **(F)** Box plots showing symmetric nearest-neighbor distances between intermediate melanoma-rich meta-niches (MN5, MN9, and MN20) and the CAF–perivascular meta-niche (MN15), including individual comparisons for MN9 and MN20. Symmetric distances were calculated as the mean of the median nearest-neighbor distances measured in both directions within each tissue sample. Each point represents an individual tissue sample. P values were calculated using two-sided Wilcoxon rank-sum tests. **(G)** Box plots showing abundance-controlled symmetric nearest-neighbor distances for the same meta-niche comparisons as in (F). Distances were calculated following random subsampling of 50 intermediate melanoma-rich meta-niche cells over 200 iterations, retaining all MN15 cells, and normalized to the median cellular nearest-neighbor spacing within each tissue sample. Each point represents an individual tissue sample. P values were calculated using two-sided Wilcoxon rank-sum tests with Benjamini–Hochberg correction for multiple comparisons.

We next investigated the anatomical distribution of these MNs across metastatic sites. BoMets were enriched in several tumor-rich niches, particularly MN20 (intermediate melanoma dominant), MN9 (intermediate melanoma–myogenic CAF (myCAFs)), and MN5 (intermediate–melanocytic), alongside the CAF–perivascular niche MN15 (**Figure 4D-E**). Conversely, immune-rich neighborhoods, including MN1 (CD8–myeloid), MN2 (CD8–melanocytic), MN4 (B-cell–CD8), and MN14 (plasma–CD8), were depleted in BoMet. These findings indicate that BoMets harbor a greater representation of intermediate melanoma-rich and stromal–perivascular niches, accompanied by a reduced abundance of immune-rich neighborhoods.

We next examined the spatial relationships between these meta-niches by calculating symmetric nearest-neighbor distances and comparing BoMets with other metastatic sites. Intermediate melanoma-rich niches (MN5, MN9, and MN20) were significantly closer to the cancer-associated fibroblasts (CAF)–perivascular niche MN15 in BoMets than in other sites. This spatial proximity was also observed when examining the intermediate melanoma–myofibroblastic CAF (myCAF) niche MN9 and the intermediate-dominant niche MN20 individually (**Figure 4F**). Using count-matched subsampling and normalization to median cellular spacing, we found that these spatial differences were largely maintained after controlling for niche abundance and differences in cellular density (**Figure 4G**). Together, these analyses reveal that BoMets are enriched in intermediate melanoma-rich and stromal–perivascular neighborhoods, with closer spatial associations between these ecosystems than at other metastatic sites.

### Endothelial cells surround melanoma bone metastases and promote an immune-suppressed microenvironment

The presence of highly organized, BoMets-associated MNs suggested that BoMets may establish a distinct global tissue architecture. To examine this possibility, we quantified pairwise spatial distances between major cell types and generated cell-type-by-cell-type distance matrices for each anatomical site. Comparing these matrices revealed how spatial relationships between melanoma cells and surrounding immune, stromal, and vascular populations differed in BoMets relative to other sites **(Figure 5A)**. This analysis showed that marrow stromal cells, ECs, pericytes, and CAFs were positioned closer to melanoma cells in BoMets, while CD8^+^ T and myeloid cells were farther away from melanoma cells. These findings suggest that the bone-metastatic tumor compartment is spatially organized near stromal and vascular populations while remaining farther from key immune populations.

**Figure 5.**
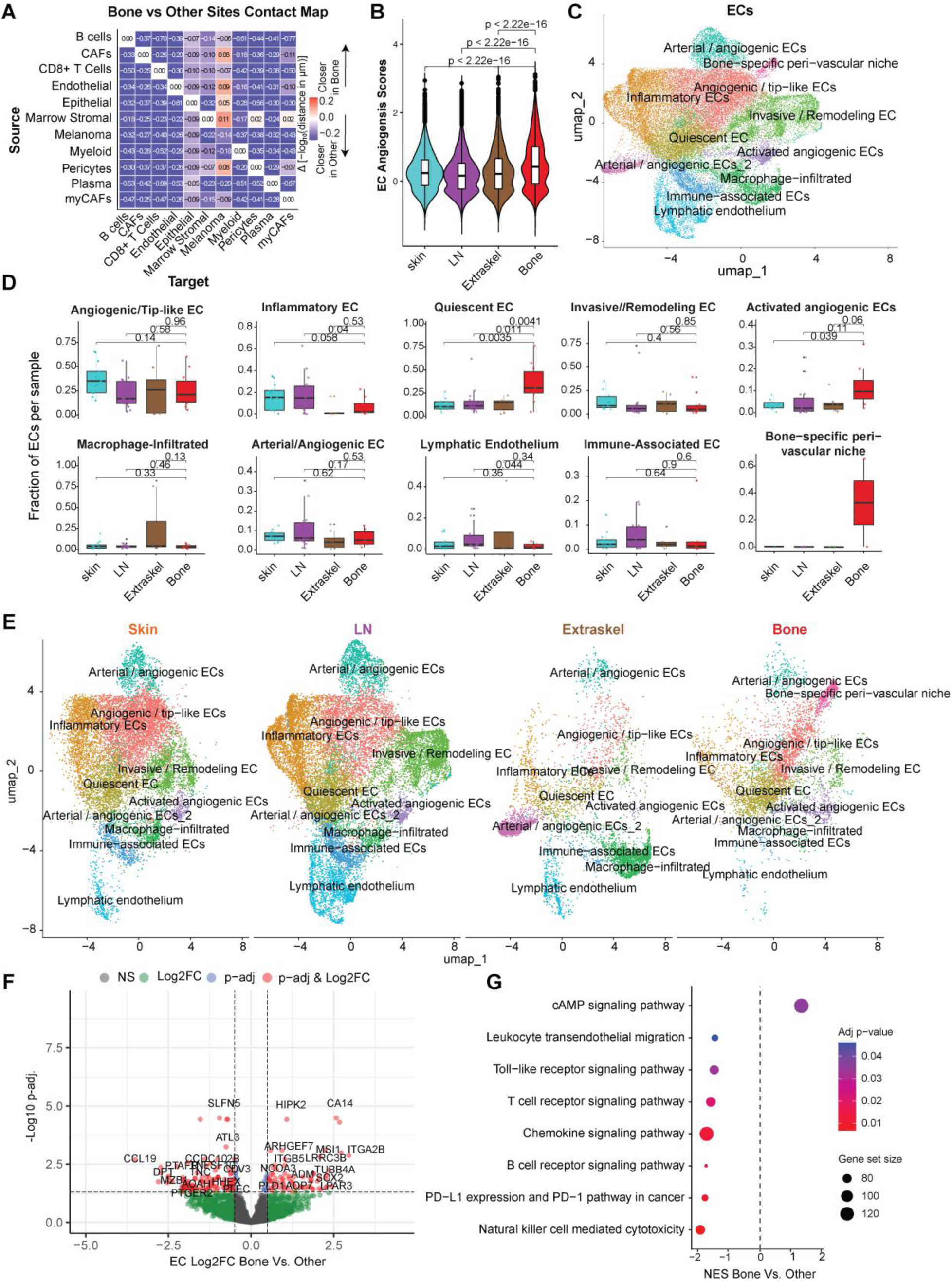
Bone metastasis-specific endothelial cells restrict immune signaling and promote immune evasion. **(A)** Differential cell-contact heatmap comparing BoMets with other metastatic sites, showing differences in log-transformed nearest-neighbor distances (originally measured in µm) between melanoma cells and cell types in the tumor microenvironment. Red indicates greater spatial proximity, whereas blue indicates reduced spatial proximity in BoMet tissue. **(B)** Violin plots showing endothelial cell angiogenesis scores in BoMets and other melanoma metastatic sites. P-values were calculated with the Wilcoxon test. **(C)** UMAP plot of endothelial lineage subtypes identified in the Xenium dataset. **(D, E)** Box plots (D) and UMAP plots (E) showing bone-specific endothelial cell subtypes. P-values were calculated using the Wilcoxon test. **(F)** Volcano plot showing differentially expressed genes between endothelial cells from BoMet and those from other metastatic sites. **(G)** Pathway analysis showing pathways enriched or depleted in bone-specific endothelial cells.

Given that EC-containing MNs were enriched in BoMets **(Figure 4D)** and positioned near melanoma cells, we asked whether the BoMet endothelial compartment contributes to immune evasion. To determine whether there were endothelial features specific to the bone metastatic site, we stratified non-bone samples by anatomical site into primary/subcutaneous skin tumors, LN metastases, and extraskeletal metastases (lung, spleen, and brain), and compared these groups with BoMets. ECs from BoMets showed increased angiogenesis signature scores compared with ECs isolated from skin, LN, or extraskeletal metastases **(Figure 5B)**, supporting an enhanced angiogenic endothelial state in the bone-metastatic niche. We next subclustered endothelial cells to determine whether the bone-metastatic vascular compartment contains distinct endothelial states that may contribute to immune evasion. This analysis identified multiple EC subtypes **(Figure 5C)**. As expected, lymphatic endothelium was enriched among ECs isolated from LN metastases **(Figure 5D-E)**. Notably, quiescent ECs, activated angiogenic ECs, and a bone-specific perivascular niche EC population were enriched in BoMets, suggesting that the bone-metastatic vascular compartment contains distinct endothelial states associated with angiogenesis and perivascular remodeling.

To define the transcriptional features of bone-enriched ECs, we compared their gene expression programs with those of ECs from other anatomical sites. This analysis revealed increased expression of *AQP7, ADM, SOX2*, and *ITGA2B*, genes associated with endothelial metabolic adaptation, vascular remodeling, and angiogenic activity (*29–32*). Conversely, BoMets-associated ECs showed reduced expression of *CCL19, TNC*, and *SLFN5*, genes linked to lymphocyte recruitment, vascular extracellular-matrix remodeling, and inflammatory/IFN signaling, respectively(*33–35*) **(Figure 5F)**. Pathway analysis further showed that ECs from BoMets were depleted for immune-interaction programs, including leukocyte transendothelial migration, T-cell receptor signaling, B-cell receptor signaling, chemokine signaling, PD-L1 expression and the PD-1 checkpoint in cancer, and NK cell-mediated cytotoxicity **(Figure 5G)**. These findings suggest that BoMet-associated ECs acquire an angiogenic and immune-restrictive transcriptional state that may contribute to reduced immune cell trafficking and surveillance within the bone-metastatic niche.

### Syngeneic murine models of melanoma recapitulate clinical features of human melanoma bone metastases

To functionally evaluate the role of ECs in mediating immune evasion in BoMets, we developed novel murine models that faithfully recapitulate the clinicopathological features of human melanoma BoMet using the MaNRAS2-1014 cell line (*36*), derived from transgenic Tyr::NRAS^Q61K^ mice (hereafter referred to as 1014), and the RMS cell line (*37*), derived from Ret-transgenic mice.

Following ultrasound-guided intracardiac injection of 1x10^5^ 1014 or RMS melanoma cells, with PBS-injected mice serving as sham controls, we evaluated the ability of each cell line to establish tumors at skeletal sites. Skeletal lesions were assessed by H&E staining and multiplex IF and compared with the corresponding sham controls (**Figure 6A**). Serum samples collected at the endpoint demonstrated significant reductions in circulating propeptide of type I collagen (P1NP), a sensitive marker of bone formation (*38*), in both 1014- and RMS-tumor-bearing mice (**Figure 6B-i, C-i**). Circulating levels of tartrate-resistant acid phosphatase 5b (TRAcP5b), which is expressed by bone-resorbing osteoclasts (*39*) and serves as a specific and sensitive blood marker of bone resorption, showed an increased trend in 1014-bearing mice compared with sham controls, whereas no change in TRAcP5b levels was observed in RMS-bearing mice (**Figure 6B-ii, C-ii**).

**Figure 6.**
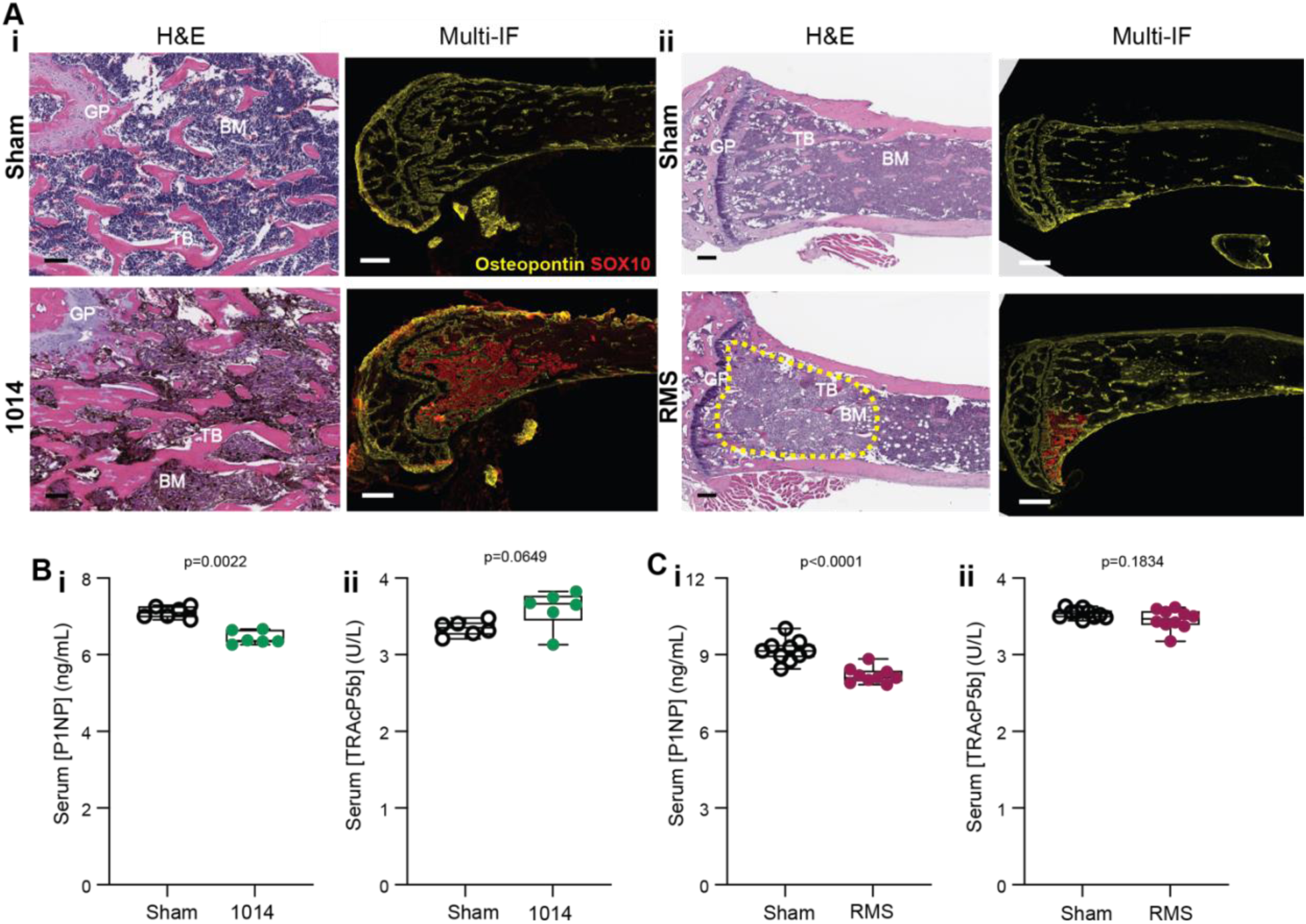
Novel syngeneic murine melanoma models metastasize to skeletal sites following intracardiac injection. **(A)** Hematoxylin and eosin (H&E) and multiplex immunofluorescence (IF) images of femora or tibiae from mice bearing 1014 (i) or RMS (ii) tumors, compared with their respective sham controls. The yellow dotted line in the H&E image outlines RMS tumor cells within the bone marrow. Scale bars in H&E images represent 50um or 200 um, as indicated. Scale bars in all multiplex IF images represent 500 um. BM, bone marrow; GP: growth plate; TB: trabecular bone. **(B, C)** Quantification of systemic levels of bone formation (P1NP; **i**) and bone resorption (TRAcP5B; **ii**) in mice bearing 1014 (B) or RMS (C) tumors, compared with their respective sham control groups. Scale bar represents 100 um. All data are presented as mean ± SD.

The 1014 and RMS models also metastasized to extraskeletal sites following intracardiac injection. The 1014 melanoma cell line is highly metastatic, with pigmented lesions confirmed in liver, lungs and kidney/adrenal glands. RMS cells also consistently metastasize to kidney/adrenal glands, followed by the liver in 30% of mice. **Table S2** summarizes the incidence of metastases in each organ for each cell line.

Overall, both the 1014 and RMS syngeneic cell lines reliably metastasize to the bone and additional organs following ultrasound-guided intracardiac injection, recapitulating many features of advanced human melanoma BoMets (*40, 41*).

### Combined Lenvatinib with anti-PD-1 treatment remodels the immune and vascular compartments and suppresses melanoma bone metastasis

Our Xenium analyses revealed that the BoMet tumor compartment is spatially organized in close proximity to stromal and vascular populations including marrow stromal cells, ECs, pericytes, and CAFs, and is located farther from key immune populations, such as CD8^+^ T cells and myeloid cells (**Figure 5A**). Specifically, BoMet-associated ECs acquired an angiogenic and immune restrictive transcriptional state that may contribute to reduced immune surveillance within the BoMet niche (**Figure 5F-G**). These findings provided a rationale for testing the effect of angiogenesis inhibitors in melanoma BoMet.

To determine whether angiogenesis inhibition suppresses BoMet growth and/or improves responses to ICI treatment *in vivo*, we injected 1014 or RMS melanoma cells i.c. into C57Bl/6J mice and allowed metastases to establish. Once established, mice received either 10mg/kg of the VEGFR inhibitor lenvatinib or corn oil daily via oral gavage, 10mg/kg anti-PD-1 or isotype control IgG2A every three days via i.p. injection, or a combination of anti-PD-1 and lenvatinib (**Figure 7A, H)**. Mice were euthanized and bones and visceral organs collected at pre-determined ethical endpoints.

**Figure 7.**
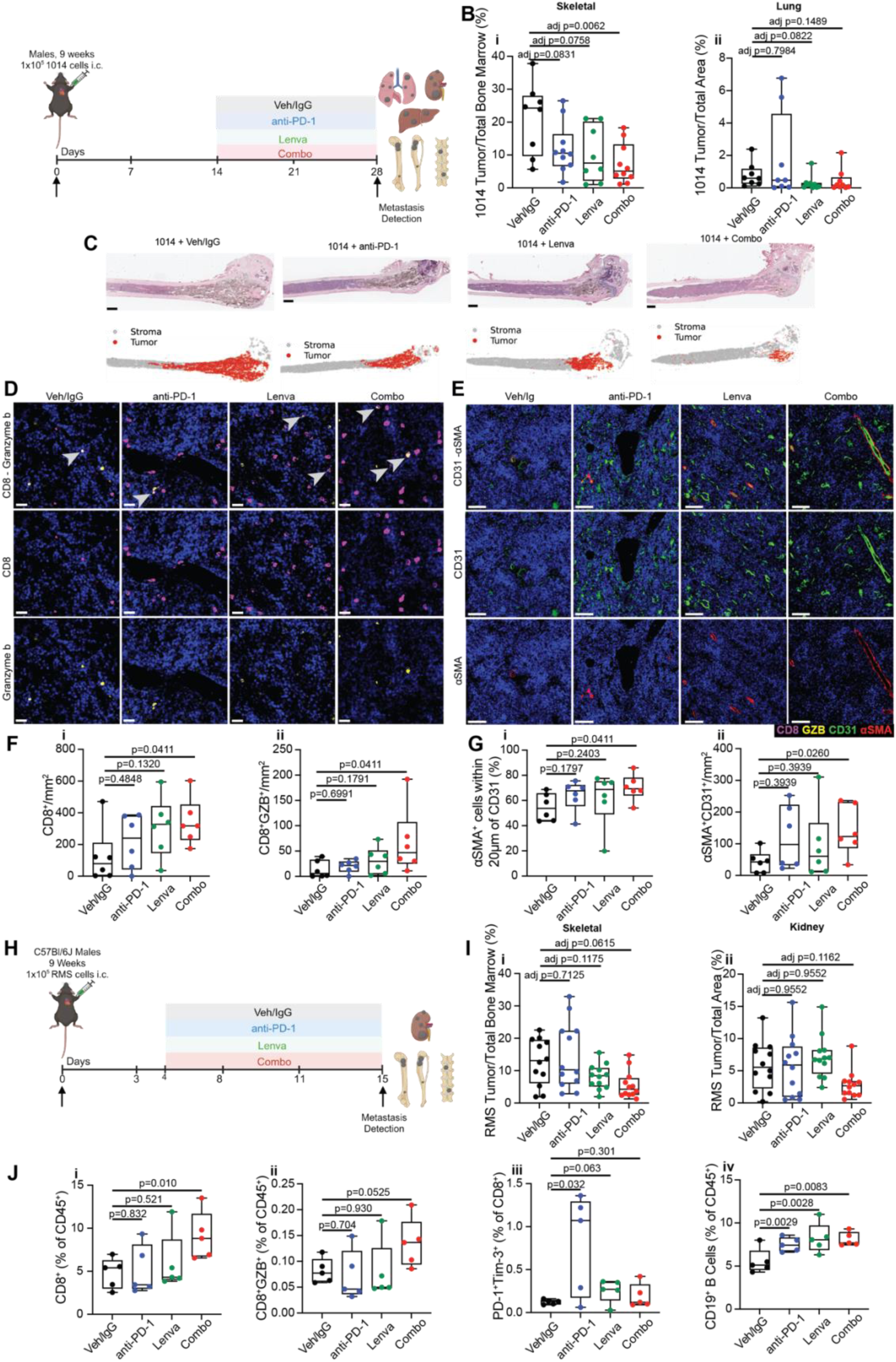
VEGFR inhibition with lenvatinib modulates melanoma metastasis in a site-specific manner. **(A)** *In vivo* experimental design in which treatment with anti-PD-1, lenvatinib, or the combination of anti-PD-1 and lenvatinib was initiated 14 days after intracardiac (i.c.) injection of 1014 melanoma cells. **(B)** Quantification of metastatic burden in the skeleton (**i**), and lungs (**ii**) of 1014-bearing mice. Adjusted p values calculated using the Holm–Bonferroni method **(C)** Representative H&E and QuPath images used to quantify skeletal tumor burden in melanoma-bearing mice treated with anti-PD-1, lenvatinib or combination of anti-PD-1 and lenvatinib. Black scale bars represent 50um. **(D, E)** Representative multiplex IF images of bone marrow from 1014-bearing mice in each treatment group. White scale bars represent 50um. **(F)** Quantification by multiplex IF of CD8^+^ cells/mm^2^ (i), and CD8^+^GZB^+^ cells/mm^2^ (ii) in bone marrow of 1014-bearing mice. **(G)** Quantification by multiplex IF of the proportion of αSMA^+^ cells within 20μm distance of CD31^+^ cells (i), and αSMA^+^CD31^+^ cells/mm^2^ (ii) from 1014-bearing mice. **(H)** *In vivo* experimental design in which treatment with anti-PD-1, lenvatinib or combination of anti-PD-1 and lenvatinib was initiated 4 days after i.c. injection of RMS melanoma cells. **(I)** Quantification of skeletal (**i**), and kidney (**ii**) metastatic burden in RMS-bearing mice. **(J)** Flow cytometry (FACS) quantification of immune cells in the bone marrow of RMS-bearing mice following treatment with anti-PD-1, lenvatinib or combination therapy. All data are presented as mean ± SD.

H&E staining combined with AI-assisted detection of tumor cells **(Figure 7C)** revealed limited effects of anti-PD-1 or lenvatinib monotherapy on BoMet tumor burden in the 1014 model **(Figure 7B-i)**, consistent with resistance to either treatment alone. In contrast, combining lenvatinib with anti-PD-1 blockade resulted in a marked reduction in BoMet burden (adjusted p value= 0.0062), highlighting the improved therapeutic efficacy of the combination treatment. Given our initial observation that ECs more strongly correlate with immune evasion in the bone microenvironment, we next analyzed extraskeletal metastases from the same mice. Anti-PD-1 monotherapy was associated with increased liver metastatic burden in the 1014 model, whereas its combination with lenvatinib reduced liver metastasis compared with vehicle/IgG control **(Figure S4)**. In contrast, the combination had limited effects on lung and kidney metastatic burden **(Figure 7Bii, S4)**, suggesting that angiogenesis inhibition can enhance therapeutic responses to ICI in an organ-specific manner.

To quantify treatment-induced changes in specific immune and vascular populations, we performed multiplex IF on a subset of 1014-bearing bones (**Figure 7D-E**). Elevations in total CD8^+^ T cells and specifically cytotoxic GZMB^+^ T cells were observed in bone marrow following combination treatment with anti-PD-1 and Lenvatinib **(Figure 7F)**. Combination treatment also increased the proportion of αSMA^+^ cells located within 20 µm of CD31^+^ vascular regions, indicating a greater association of mural cells with blood vessels **(Figure 7G-i)**. This was accompanied by increased CD31^+^αSMA^+^ cell density, consistent with enhanced vascular maturation **(Figure 7E, G-ii)**.

The RMS melanoma model also showed resistance to anti-PD-1 monotherapy, whereas combined PD-1 blockade and VEGFR inhibition selectively reduced BoMet burden (**Figure 7I-i**), while no effect was observed in renal metastases **(Figure 7I-ii)**. To investigate the immune changes associated with this response, we performed flow cytometry on bone marrow from RMS-bearing mice. Combination treatment resulted in increased total CD8^+^ T cells, cytotoxic GZMB^+^CD8^+^ T cells, and B cells **(Figure 7J)**, as well as total CD4^+^ T cells, GZMB^+^CD4^+^ T cells, and neutrophils (**Figure S5**). Notably, anti-PD-1 monotherapy increased exhausted PD-1^+^ Tim3^+^ CD8^+^ T cells, despite having limited effects on BoMet burden (**Fig. 7J-iii**). In contrast, combination therapy did not alter macrophage, monocyte or NK cell abundance **(Figure S5)**, suggesting that the reduction in tumor burden is primarily associated with improved T-cell responses.

Overall, our *in vivo* models demonstrate that angiogenesis inhibition with lenvatinib sensitized BoMets to anti-PD-1 treatment. These results suggest that normalizing the BoMet-associated vasculature within the bone marrow could be an effective strategy to improve the efficacy of ICI treatment for melanoma BoMets.

## Discussion

In this study, we used spatial omics and functional studies in mouse models to investigate how melanoma adapts to distinct metastatic sites. We show that the immune, myeloid, stromal, and vascular composition of melanoma metastases differs across anatomical sites, supporting the concept that each tissue imposes a distinct selective microenvironment. Using BoMets as a model, we identified a particularly immune-deprived metastatic ecosystem, a finding reproduced across two patient cohorts and three independent spatial approaches. BoMets were enriched for an intermediate melanoma cell state associated with immune-suppressive programs and reduced T-cell activity. In parallel, BoMet-associated endothelial cells acquired a distinct angiogenic and immune-restricted state and formed vascular niches closely associated with tumor cells but spatially separated from T cells. Functionally, combining VEGFR inhibition with PD-1 blockade reduced BoMet burden and increased total and cytotoxic T-cell populations. Together, these findings identify BoMet as a distinct immunosuppressive metastatic ecosystem and implicate the endothelial compartment as a key contributor to immune evasion and a potential therapeutic vulnerability.

Metastatic cancer treatments are largely determined by tumor type. In melanoma, ICI remains the standard first-line treatment regardless of metastatic site, while targeted therapies are available for patients with actionable genetic alterations. However, a growing body of evidence suggests that metastatic sites can respond differently to ICI. Even within the same patient, individual metastatic lesions can show discordant responses, with some sites responding while others remain refractory (*9*). In melanoma, liver metastases have been associated with reduced overall responses to ICI, and BoMets are among the most treatment-resistant metastatic sites (*9, 42*). These clinical observations suggest that anatomical context can influence therapeutic response independently of the tumor’s genetic features. Our findings suggest that the metastatic site may also need to be considered when developing treatment strategies for advanced melanoma. This is supported by our finding that ECs were a key component of the immune-evasive niches identified in BoMet, whereas similar endothelial features were not observed in lung metastases. Consistent with this site-specific effect, VEGFR inhibition did not improve responses to PD-1 blockade in lung or renal metastases in our models. These findings raise the possibility that the benefit of combining angiogenesis inhibition with ICI may depend, at least in part, on the anatomical site of disease. It would therefore be interesting to investigate metastatic-site-specific responses in trials such as LEAP-003 (NCT03820986) (*43*), which did not demonstrate an overall benefit from adding lenvatinib to pembrolizumab, although an initial response had been observed in a prior Phase II trial (LEAP-004; NCT03776136) (*44*). Interestingly, a phase II trial of pembrolizumab combined with the anti-VEGF antibody bevacizumab in patients with untreated melanoma brain metastases reported an intracranial response rate of 54%, with median intracranial progression-free survival of 2.2 years and an overall survival of 4.3 years (*45*). Although these findings cannot establish a site-specific benefit without a randomized comparison, they suggest that VEGF inhibition combined with ICI may have therapeutic activity in selected anatomical settings. Together with our findings in BoMets, these observations highlight the importance of evaluating treatment responses according to metastatic site. This consideration may become particularly relevant as therapeutic strategies simultaneously targeting angiogenesis and immune checkpoints continue to advance, including bispecific antibodies targeting VEGF and PD-1, such as ivonescimab (AK112), which are currently under clinical investigation in advanced solid tumors (*46*).

The site-specific programs identified in our study were not confined to a single cellular compartment, but instead reflected coordinated adaptations across tumor, immune, stromal, and vascular populations. This is consistent with the long-standing “seed and soil” model of metastasis, which proposes that metastatic growth depends on interactions between disseminated tumor cells and the specific microenvironment of the organ they colonize (*5, 47*). More recent studies have expanded this concept by showing that tissue-specific immune and stromal environments can strongly influence tumor growth and antitumor immunity (*7*). In melanoma, multi-organ profiling has similarly identified organ-specific tumor and immune programs, supporting the idea that metastatic tumors continue to adapt to the tissues in which they grow (*48*). While some transcriptional programs in our study were shared across metastatic sites, others were selectively enriched within specific anatomical environments and coordinated across multiple cell types. This was particularly evident in BoMets, where enrichment of an intermediate melanoma cell state was accompanied by depletion of T-cell-rich niches, increased vascular and stromal niches, and the emergence of distinct angiogenic endothelial states. Consistent with this multicellular organization, a recent pan-cancer single-cell atlas of human BoMets identified coordinated changes across malignant, immune, endothelial, osteoblast, and osteoclast populations, including enrichment of exhausted CD8^+^ T cells and BoMet-associated endothelial states (*49*). Together, these findings suggest that metastatic adaptation is not simply a tumor-cell-intrinsic process but instead involves coordinated remodeling of the local multicellular ecosystem. Such adaptation may allow metastatic tumors to exploit tissue-specific features of the host organ to support growth and evade immune surveillance.

Melanoma cell adaptation was a major component of the site-specific changes observed in our study. BoMets were enriched for an intermediate melanoma state characterized by concomitant melanocytic and neural crest features. Interestingly, this state was characterized not only by reduced immune-interaction programs, but also by enrichment of developmental pathways associated with the skeletal microenvironment, including WNT and BMP signaling. Increased expression of genes such as *BMP7, GDF7, WNT1*, and *WNT3A* is consistent with melanoma cells adapting to bone by engaging developmental programs involved in skeletal tissue homeostasis. Similar adaptations have been described in other malignancies. In prostate cancer BoMet, signals from the bone microenvironment, including BMP and WNT pathways, regulate metastatic tumor-cell states and persistence within bone, while studies of breast and prostate cancer have described osteomimicry, whereby metastatic tumor cells acquire molecular features normally associated with bone cells (*50, 51*). More recently, experimental selection of oral squamous carcinoma cells within bone generated a phenotypically and metabolically distinct tumor-cell population with increased migratory and invasive capacity, providing direct evidence that the osseous environment can select for stable tumor-cell adaptations (*52*). Together with our findings, these studies support a model in which colonization of bone is accompanied by active remodeling of tumor-cell identity rather than simply expansion of an unchanged metastatic population. In melanoma, this adaptation was accompanied by reduced expression of chemokines and immune-interaction molecules, suggesting that adaptation to the bone environment may simultaneously support tumor fitness and limit immune surveillance.

Our study implicates ECs as active mediators of immune evasion in melanoma BoMet. Rather than being a passive component of the tumor microenvironment, our findings suggest that ECs are key components of tumor-associated niches in bone. The increased abundance of tumor-EC niches, together with the closer proximity of ECs to melanoma cells, their immune-restricted transcriptional programs, and the enrichment of distinct angiogenic EC states, indicate that ECs actively contribute to the organization of the BoMet microenvironment. Evidence from other bone malignancies supports an immunoregulatory role for ECs. In multiple myeloma, bone marrow ECs can sustain suppressive CD8^+^ T-cell populations (*53*), while in osteosarcoma, distinct EC states have been shown to promote CD8^+^ T-cell exhaustion (*54*). In prostate cancer BoMets, tumor-induced endothelial reprogramming can also promote an immunosuppressive myeloid microenvironment (*55*). However, whether ECs spatially organize immune exclusion in established solid-tumor BoMets remains poorly understood. Our findings extend these observations by suggesting that BoMet-associated ECs contribute to the spatial organization of immune exclusion and to a microenvironment associated with reduced antitumor T-cell activity.

Our functional studies further support a role for the vascular compartment in regulating immune responses in BoMet. VEGFR inhibition normalized the bone marrow vasculature, reduced BoMet burden, and enhanced the response to PD-1 blockade. The reduction in BoMet was accompanied by increased total and cytotoxic T-cell populations, whereas PD-1 blockade alone increased exhausted PD-1^+^TIM3^+^ CD8^+^ T cells, with limited tumor control. The combination strategy also reduced liver metastatic burden in the 1014 model, while showing limited efficacy against lung and kidney metastases within the same animals. In the RMS model, the combination had a limited effect on renal metastases. These data support a site-specific role for the vascular microenvironment to improve ICI response. In clinical trials of metastatic osteosarcoma (*56*) and renal cell carcinoma (*57*), lenvatinib combined with PD-1 blockade, including pembrolizumab, led to improved progression-free survival, objective response rates, and duration of response compared to single-agent treatment strategies. Together, these findings suggest that the vascular state of BoMet may restrict the effectiveness of ICI and that targeting this compartment can create a more permissive environment for antitumor immunity.

A limitation of our study is that the human spatial analyses are cross-sectional and therefore cannot determine whether the bone microenvironment induces the observed melanoma and endothelial states or selectively supports cells already predisposed to these phenotypes. Nevertheless, the consistency of these findings across independent spatial approaches and their functional validation *in vivo* support a model in which metastatic site actively shapes both tumor and microenvironmental states. Another limitation is that lenvatinib is a non-specific tyrosine kinase inhibitor (*58*). Therefore, some effects of lenvatinib treatment in BoMets may result from inhibition of other receptors and cell populations, including tumor cells, in addition to VEGFR signaling in ECs. However, the limited antitumor effect in extraskeletal metastases in both syngeneic models argues against a predominantly tumor-cell-intrinsic effect of lenvatinib, while the observed vascular remodeling supports a direct effect on EC maturation. Complementary approaches, such as anti-VEGFA antibodies combined with anti-PD-1 would further support the specificity of the observed effects.

Overall, our study identifies bone as a distinct immune-suppressed metastatic ecosystem in melanoma and demonstrates that site-specific adaptations extend across tumor, immune, stromal, and vascular compartments. These findings suggest that anatomical context should be considered alongside tumor genotype when studying metastatic progression and therapeutic resistance.

## Materials and Methods

### Study Cohort

Formalin-fixed paraffin-embedded (FFPE) tumor samples were prospectively collected from melanoma patients enrolled in the Interdisciplinary Melanoma Cooperative Group Database (IMCG) at NYU Langone Health (IRB #10362). Inclusion criteria for this clinicopathological database included patients who presented to the Laura and Isaac Perlmutter Cancer Center (2002–2018) with melanoma and were accrued within two months of diagnosis. All patients signed NYU Langone Health Institutional Review Board-approved consent authorizing the use of their specimens for research and follow-up.

### Xenium spatial transcriptomic data processing and integration

Xenium spatial transcriptomic data were processed in R using Seurat and BPCells. Individual sample-level Seurat objects from multiple Xenium runs were updated to the current Seurat object structure, assigned sample-specific cell identifiers, and supplemented with sample and patient metadata. RNA count matrices were converted to disk-backed BPCells matrices and merged while retaining sample-specific count layers.

Samples failing dataset-level quality control were excluded. Samples with fewer than 5,000 cells were excluded from downstream analyses. At the cell level, cells with fewer than 5 detected genes or fewer than 50 total transcripts were excluded. For datasets generated across different Xenium runs, analyses were restricted to genes shared between datasets.

RNA counts were log-normalized using NormalizeData, and variable features were identified using FindVariableFeatures. Leverage-score sketching was performed using SketchData, with up to 5,000 cells sampled per sample/layer. Sketched data were scaled and subjected to principal component analysis (PCA). RPCA and Harmony integration were evaluated using IntegrateLayers, and Harmony integration was used for subsequent analyses. Nearest-neighbor graphs, clustering, and UMAP were generated from the Harmony-integrated space using the first 30 dimensions. The integrated representation and cell annotations were then projected to the complete dataset using ProjectIntegration and ProjectData for downstream analyses.

Major cell populations and melanoma transcriptional states were manually annotated based on cluster-specific differential expression and established lineage- and state-defining genes. Cluster markers were identified using FindAllMarkers. The final dataset included melanoma cells, immune populations, endothelial and epithelial cells, and stromal populations, as well as distinct melanoma transcriptional states.

### Lineage-specific subclustering and cell-state annotation

T-cell, myeloid, and endothelial compartments were independently extracted from the integrated Xenium dataset and analyzed using a common lineage-specific workflow. RNA assay layers were joined using JoinLayers, followed by log normalization, variable-feature identification, scaling, PCA, nearest-neighbor graph construction, clustering, and UMAP dimensionality reduction. Initial lineage-specific clustering was performed using 30 calculated PCs, with the first 20 PCs used for neighbor finding and clustering at a resolution of 0.4. Cluster markers were identified using FindAllMarkers, and clusters were manually assigned based on their transcriptional profiles.

Clusters showing evidence of contamination by unrelated cell lineages were removed before final annotation, and the retained cells were reprocessed as needed. For the refined T-cell analysis, cells were reclustered using the first 30 PCs at a resolution of 0.5. Myeloid cells were similarly reprocessed following removal of contaminating clusters, with final clustering performed using the first 20 PCs at a resolution of 0.3.

### Cell-type and cell-state abundance analysis

Cell-type and lineage-specific cell-state abundances were calculated at the biological-sample level. For each sample, the number of cells assigned to each population was divided by the total number of cells within the corresponding compartment. Cell states absent from an otherwise represented sample were assigned a count of zero before calculating proportions.

Differences in cell-state proportions among primary, LN, lung, and BoMet samples were assessed using Kruskal-Wallis tests. Pairwise comparisons of individual metastatic sites with Primary tumors, as well as comparisons of each anatomical site with all remaining sites, were performed using Wilcoxon rank-sum (Mann-Whitney) tests. For site-versus-all-other-site analyses, enrichment was calculated as the difference between the mean proportion at the indicated site and the mean proportion across all other sites.

### Pseudobulk differential expression and pathway analysis

Differential expression analyses were performed using sample-level pseudobulk profiles to avoid treating individual cells as independent biological replicates. For each cell type or transcriptional state, raw RNA counts were summed across cells from the same biological sample and anatomical-site group. Differential expression was then performed using DESeq2.

For four-site analyses, the DESeq2 design included anatomical site, with primary melanoma used as the reference for BoMet, LN, and lung metastases comparisons. For BoMet-focused analyses, samples were classified as BoMet versus Other/Non-Bone and analyzed using the corresponding binary site factor. For endothelial and CD8^+^ T-cell BoMets-versus-Other analyses, genes with fewer than 10 total counts across pseudobulk samples were excluded before model fitting. Differentially expressed genes were ranked according to the DESeq2 statistic or log2 fold change, as appropriate for downstream enrichment analyses.

Gene-set enrichment analyses were performed using clusterProfiler, fgsea, and msigdbr. For the multi-site melanoma-state analysis, genes were ranked by the DESeq2 Wald statistic and enrichment was evaluated using MSigDB Hallmark gene sets with fgsea. For focused BoMets-versus-Other comparisons, ranked genes were evaluated using Hallmark, Gene Ontology Biological Process, and KEGG collections. Positive normalized enrichment scores represented enrichment in the metastatic site used as the numerator of the corresponding contrast.

### Functional signature analysis

Selected functional transcriptional programs were quantified using predefined gene signatures. For cell-level Xenium analyses, signature scores were calculated using Seurat AddModuleScore. Endothelial angiogenesis scores were calculated using a predefined gene signature comprising *VEGFA, KDR, ANGPT2, TEK, PECAM1, ESM1*, and *DLL4*. Scores were calculated using Seurat AddModuleScore and compared across anatomical sites using Wilcoxon rank-sum tests.

For selected CD8^+^ T-cell analyses, raw counts were aggregated by sample, normalized using trimmed mean of M-values normalization in edgeR, and transformed to log counts per million with a prior count of 1. Expression values were standardized for each gene across samples, and pseudobulk signature scores were calculated as the mean standardized expression across genes belonging to each predefined functional program.

### GeoMx Digital Spatial Profiling analysis

NanoString GeoMx Digital Spatial Profiling was used as an independent spatial transcriptomic validation platform in patient-matched primary and metastatic melanoma samples. Endogenous probe counts were retained, and probes mapping to the same target gene were summed to generate gene-level count matrices. Areas of illumination/regions of interest (ROIs) were separated into tumor, immune, and stromal compartments according to their segment annotation.

For the patient-matched primary-versus-BoMet cohort, differential expression was performed independently within tumor, immune, and stromal compartments using DESeq2. Patient identity was incorporated into the model to account for the matched experimental design, using ∼ patient + site, with BoMet contrasted against the corresponding primary tumor.

For the independent patient-matched primary-versus-lung cohort, tumor and tumor-microenvironment ROIs were analyzed separately using DESeq2 with a paired ∼ patient + p_v_m design, with metastatic lesions contrasted against primary tumors. Hallmark pathway enrichment was performed using DESeq2-ranked genes and MSigDB gene sets.

Cellular enrichment within GeoMx immune and stromal ROIs was estimated using xCellAnalysis applied to DESeq2-normalized expression matrices. xCell scores were compared between anatomical sites at the ROI level using two-sided Wilcoxon rank-sum tests. Individual ROIs represented the observations used for these comparisons, and nominal P values were reported.

Functional immune scores in the GeoMx datasets were calculated from log2-transformed normalized expression as the average expression of genes within predefined immune programs. The cytotoxicity signature included *CD8A, CD8B, GZMB, PRF1, NKG7*, and *IFNG*; the exhaustion signature included *PDCD1, LAG3, TIGIT, HAVCR2*, and *CTLA4*; and the IFN-response signature included *STAT1, CXCL9, CXCL10, IRF1*, and *IFNG*. Scores were calculated independently for each ROI.

### Spatial cell-distance analysis

Spatial coordinates for individual cells were obtained from each Xenium tissue region using GetTissueCoordinates. Pairwise spatial relationships between annotated cell populations were quantified by identifying, for each source cell, the nearest cell belonging to a specified target population using nearest-neighbor searching with k = 1. The mean source-to-target nearest-neighbor distance was calculated for each tissue region and subsequently averaged within anatomical-site groups.

For visualization of spatial proximity, average distance matrices were transformed to contact scores using -log10(d + 10^-6), with higher values representing closer spatial association. Contact values were clipped to the 5th and 95th percentiles for visualization. Differential contact maps were generated by subtracting the corresponding matrix for the comparator site from the BoMet contact matrix.

### Spatial neighborhood and meta-niche analysis

Cellular spatial neighborhoods were defined using each cell as a neighborhood center. All neighboring cells within a 40-µm radius were identified using the frNN radius-based nearest-neighbor algorithm, and neighborhoods were represented by the fractional composition of annotated cell types. A minimum of four neighboring cells was specified for neighborhood analysis.

To reduce computational redundancy, identical neighborhood-composition vectors were collapsed after rounding composition values to six decimal places. Unique neighborhood profiles were clustered by k-means using 24 clusters, selected based on an exploratory elbow analysis showing diminishing improvements in within-cluster sum of squares beyond approximately 20–24 clusters, together with biological interpretability, 25 random starts, and a fixed random seed of 123. The resulting clusters were defined as meta-niches and mapped back to the individual cells and tissue regions from which they originated. Meta-niche composition was summarized based on the mean abundance of individual cell types within each neighborhood class, including identification of the dominant cellular constituents.

BoMet-associated meta-niche enrichment was assessed by comparing the occurrence of each meta-niche in BoMet versus all other anatomical sites using Fisher’s exact test and calculating the corresponding odds ratio. P values were adjusted for multiple testing across all 24 meta-niches using the Benjamini–Hochberg method.

To assess the spatial relationships between meta-niches, we calculated nearest-neighbor distances between cells assigned to selected meta-niches within each tissue sample using the RANN nearest-neighbor algorithm. For each meta-niche pair, distances were calculated bidirectionally, and a symmetric distance was obtained by averaging the median nearest-neighbor distances in both directions. Meta-niches containing fewer than 20 cells per sample were excluded from the corresponding comparison. We evaluated the spatial proximity of intermediate melanoma-rich meta-niches (MN5, MN9, and MN20), individually and collectively, to the CAF– perivascular meta-niche (MN15). Symmetric distances were compared between bone metastases and other anatomical sites using two-sided Wilcoxon rank-sum tests, with each tissue sample considered an independent observation. To control for differences in niche abundance, 50 cells from the intermediate melanoma-rich meta-niches were randomly subsampled within each tissue sample, while all MN15 cells were retained. This procedure was repeated 200 times, and the median symmetric distance across iterations was normalized to the median nearest-neighbor spacing of all cells within each tissue. Normalized distances were compared between bone metastases and other anatomical sites using two-sided Wilcoxon rank-sum tests, with Benjamini– Hochberg correction applied across the three comparisons.

### Multiplexed Immunofluorescence analysis

Multiplex immunofluorescence images were analyzed using the HALO HighPlex FL v4.3.2 software (Indica Labs). Nuclei were segmented using the Nuclei Seg V2 (HALO AI) model applied to the DAPI channel with a cytoplasmic expansion of 2.5 µm and maximum cell area of 600 µm². Following segmentation, S100B, CD31 and CD3ε-positive cells were identified based on individual marker signal intensities, and per-cell quantification data were exported. The abundance of CD3e and CD31-positive cells were calculated as percentages of total segmented cells.

### Mouse Experiments

#### Melanoma cell lines

The MaNRAS2-1014 (hereafter, 1014) cell line was kindly provided by Dr. Lionel Larue from Institut Curie (Orsay, France). 1014 cells were cultured in Ham’s F-12 (Corning) supplemented with 10% fetal bovine serum (FBS) and 1% 10,000U/mL penicillin-streptomycin (P/S) (Gibco, Thermo Fisher Scientific). The RMS cell line was kindly provided by Dr. Neta Erez from Tel Aviv University (Tel Aviv, Israel). RMS cells were cultured in RPMI-1640 (Corning) supplemented with 10% FBS and 1% P/S. Cells were passaged and detached with 0.025% trypsin-EDTA (1X, Gibco, Thermo Fisher Scientific). These cell lines were routinely tested every two weeks for *Mycoplasma* detection according to established protocols (*59*).

#### Experimental mice

All experiments were conducted following protocols approved by the NYU Institutional Animal Care Use Committee (IACUC) (protocol number s16-00051). Male C57BL/6 mice (Jackson Laboratory, Cat# 000664) at 9 weeks old were used for all *in vivo* studies unless otherwise stated.

To generate syngeneic models of bone metastasis, 1x10^5^ cells /100uL 1014 or RMS cells suspended in PBS were injected via ultrasound (FujiFilm Vevo 3100 Ultrasound, FUJIFILM VisualSonics) guided intracardiac injections. A group of sex- and age-matched mice instilled with PBS were used as sham controls for each respective cell line. All animals were euthanized when tumor-bearing mice presented with symptoms of distress, paralysis or >20% weight loss. Prior to euthanasia, serum was harvested by retro-orbital (RO) bleeding from all mice to assess systemic expression of bone turnover markers through serum enzyme-linked immunosorbent assay (ELISA) analyses. Mice were then humanely euthanized according to approved protocols. Soft organs including liver, lungs and kidneys were fixed with 10% formalin for 24 hours and processed for formalin fixation and paraffin embedding (FFPE). FACS analysis was performed with bone marrow flushed from right tibiae from RMS tumor-bearing mice treated with monotherapy or anti-PD-1/lenvatinib combination. Left femora, tibia and spine were decalcified with 0.5M (pH 8.0) with daily changes for 2 weeks before being processed for FFPE and analyzed for histological quantification.

#### Anti-PD-1 and lenvatinib treatments

Anti-PD-1 (Clone RMP1-14, BioXCell) and its respective control antibody (IgG2a, anti-trinitrophenol Clone 2A3, BioXCell) were delivered at a dose of 10mg/kg intraperitoneally three times weekly. Lenvatinib (Cat. No.: HY-10981, MedChemExpress) was delivered via oral gavage at a dose of 10mg/kg daily. Corn oil was used as a negative control for lenvatinib. No adverse effects of any agent were noted in mice, and all agents were delivered at the maximum tolerable dose.

### Enzyme-linked immunosorbent assay

Mouse serum was extracted after 1mL of murine blood was collected in 1.5mL eppendorf tubes via RO bleeding. Samples coagulated at room temperature for 1 hour prior to centrifugation for 10 minutes at 6000rpm. The top layer of the supernatant was carefully aspirated without disturbing the blood pellet and was stored at -80°C until needed. ELISA kits were used to detect murine tartrate-resistant phosphatase 5b (TRAcP5b) and procollagen type 1 N-propeptide (P1NP) (Immunodiagnostic Systems, UK) in murine sera following the manufacturer’s instructions.

### Histology

After fixing in 10% formalin for 24 hours at 4°C, bone samples were decalcified in 0.5M ethylenediamine tetraacetic acid (EDTA)(pH 8.0) and then dehydrated through graded ethanols and xylene and infiltrated with paraffin (Paraplast X-tra, Leica SKU 39603002) on a Leica Peloris II tissue processor. For multiplexed immunofluorescence of FFPE bone samples, murine bones were sectioned onto Nexterion Hydrogel Slides (Schott North America Inc, Cat. No. NC0782819). Liver, lungs and kidneys were fixed in 10% formalin for 24 hours at 4°C then processed for paraffin embedding as explained previously. Embedded tissues were sectioned at 5 µm and stained with hematoxylin (Leica, 3801575) and eosin (Leica, 3801619) on a Leica ST5020 automated stainer to evaluate histology. Adjacent sections were immunostained on a Leica BondRx autostainer, according to the manufacturers’ instructions.

### Quantification of metastasis burden from H&E-stained sections

Whole-slide H&E-stained images were analyzed using QuPath v0.7.0. Following project creation, representative regions of 500 µm² were selected for classifier training. Cells were identified using Watershed Cell Detection with optical density sum as the detection image (requested pixel size, 0.5 µm; background radius, 8 µm; sigma, 1.5 µm; cell expansion, 5 µm; minimum cell area, 10 µm²; maximum cell area, 300 µm²). Cell measurements were smoothed at 25, 50, and 75 µm, and an object classifier was trained to distinguish tumor, bone marrow, and bone cells. Cell counts were exported, and tumor burden was calculated as the percentage of tumor cells relative to the total number of tumor and bone marrow cells. For each mouse, tumor burden was averaged across images within each bone (femur, tibia, and spine), followed by averaging across the three bones to obtain a single value per mouse. Statistical comparisons between treatment groups and vehicle controls were performed using two-sided Mann–Whitney U tests. P-values were adjusted for multiple comparisons using the Holm–Bonferroni method, with correction applied independently within each anatomical site.

### Opal Staining and Multispectral Image Acquisition

#### Opal Multiplex Staining

Sections were immuno-stained on a Leica BondRx auto-stainer according to the manufacturer’s instructions. In brief, sections were deparaffinized, followed by antigen retrieval with either ER1 (Leica, AR9961; pH9) or ER2 (Leica, AR9640; pH9) retrieval buffer at 100°C for 20 minutes. Sections were then treated with 3% H_2_O_2_ to inhibit endogenous peroxidases. After blocking with Primary Antibody Diluent (Leica, AR93520), slides were incubated with the first primary antibody and secondary HRP polymer pair, followed by HRP-mediated tyramide signal amplification with a specific Opal® fluorophore. Once the Opal® fluorophore was covalently linked to the antigen, primary and secondary antibodies were removed with a heat retrieval step. This sequence was repeated 2 more times with subsequent primary and secondary antibody pairs, using a different Opal fluorophore with each primary antibody (see **Table S3** for primary antibody sequence and reagent details). After antibody staining, sections were counterstained with spectral DAPI (Akoya Biosciences, FP1490) and mounted with ProLong Gold Antifade (ThermoFisher Scientific, P36935). All primary and secondary antibody details are described in **Table S3**.

#### Multispectral Image Acquisition

Semi-automated image acquisition was performed on a PhenoImager HT (previously Vectra® Polaris) multispectral imaging system by Quanterix-Akoya Biosciences. An initial scan at 20x (0.75 NA) magnification was performed to establish the appropriate exposure settings. Then, using annotations from the initial scan, a spectral unmixing library was generated with HT software (v 2.1.0) and InForm® (V 3.1.0). This library was used to create an “unmixed” scanning protocol. Slides were then imaged a second time at 20x (0.75 NA) magnification with the unmixed protocol, producing spectrally unmixed whole slide qptiff scans. These image files were uploaded to the NYUGSoM’s OMERO Plus image data management system (Glencoe Software).

#### Multiplex IF analyses

Multiplex IF images were analyzed using QuPath v0.7.0. Representative regions of 500 µm² were selected for classifier training, and cells were detected using Watershed Cell Detection with DAPI as the detection channel (requested pixel size, 0.5 µm; background radius, 10 µm; sigma, 1.0 µm; cell expansion, 5 µm; minimum cell area, 10 µm²; maximum cell area, 400 µm²). Individual object classifiers were trained for CD8, SOX10, granzyme B, CD11b, CD31, and αSMA, and subsequently combined into a composite classifier to identify marker-positive and co-expressing cell populations. Cell classifications and tissue annotations were exported for downstream analysis. Marker-positive cell densities were calculated relative to the annotated tissue area (cells/mm²), and relative abundances were calculated as percentages of total detected cells. To assess vascular association, the percentage of αSMA-positive cells located within 20 µm of CD31-annotated regions was determined using signed distances between cell centroids and vascular annotations. The reciprocal association between CD31-positive cells and αSMA-annotated regions was also evaluated. Measurements were summarized for each mouse, and treatment groups were compared with Vehicle/IgG2A using two-sided Wilcoxon rank-sum tests.

#### Flow Cytometry

Bone marrow was flushed from the right tibias with 2% FBS in PBS following removal of proximal and distal ends. Samples were cut longitudinally, bone fragments were scraped, and all components were then flushed out with 2% FBS in PBS using a 23G needle and passed through a 100um filter and centrifuged for 4 minutes at 1120rpm. Red blood cells (RBCs) were lysed using ammonium chloride (StemCell Technologies) for 1 minute, then re-suspended in 2% FBS in PBS before centrifuging for 4 minutes at 1120rpm. RBC-lysed samples were then blocked with anti-mouse CD16/32 (BioLegend Catalogue #101302) and incubated with fluorescently conjugated antibodies at 1:200 dilution. The T-cell panel included antibodies against CD45 (BD Biosciences, Cat. No. 564279; RRID: AB_2651134), CD4 (BD Biosciences, Cat. No. 612844), CD8α (Cytek, Cat. No.65-0081-U100), CD44 (Cytek, Cat. No. 60-0441-U100), granzyme B (Thermo Fisher Scientific, Cat. No. MHGB04; RRID: AB_10372671), Ki-67 (Thermo Fisher Scientific, Cat. No. 48-5698-80; RRID: AB_11151155), FOXP3 (BioLegend, Cat. No. 126407; RRID: AB_1089116), PD-1 (BioLegend, Cat. No. 135225; RRID: AB_2563680), and TIM-3 (BioLegend, Cat. No. 75833-230).

The myeloid-cell panel included antibodies against NK1.1 (BioLegend, Cat. No. 108710; RRID: AB_313397), CD11b (BioLegend, Cat. No. 101243; RRID: AB_2561373), CD11c (BioLegend, Cat. No. 117333; RRID: AB_11204262), Ly-6C (BioLegend, Cat. No. 128012; RRID: AB_1659241), Ly-6G (BioLegend, Cat. No. 127618; RRID: AB_1877261), I-A/I-E (BioLegend, Cat. No. 107632; RRID: AB_2650896), and F4/80 (Thermo Fisher Scientific, Cat. No. 12-4801-82; RRID: AB_465923). Flow cytometric analyses were performed using the Symphony A5 analyzer (BD Biosciences) using BD Diva Software v8. Analysis was performed using FlowJo v10.10.1 (Tree Star Inc.).

### Statistical Analysis

All *in vivo* results were analyzed using Prism software (GraphPad Software, Inc., La Jolla, CA, USA). All data are presented as mean with error bars representing standard deviation. P-values were adjusted using the Holm-Bonferroni method to account for multiple comparisons. P-values less than 0.05 were considered statistically significant.

## Data Availability

Xenium spatial data were deposited as GEO datasets (GSE316387 and GSE354160).

## Funding

This project was supported by an NIH/NCI Melanoma SPORE grant P50CA225450 (to E.H. and I.O.), U54CA2630001 of the Metastasis Research Network (to M.S., E.H. and I.O.), and R21CA297650 (E.H.); a National Cancer Center (NCC) Postdoctoral Fellowship and a Melanoma Research Foundation (MRF) Career Development Award 1593888 (to M.K.S). The Genomics Technology Center, the Experimental Pathology Core, Preclinical Imaging and Flow Cytometry Cores are supported by the Cancer Center Support Grant NIH/NCI P30CA16087. The PhenoImagerHT Multispectral imaging system in the Experimental Pathology Core was initially purchased through a Shared Instrumentation Grant S10 OD021747.

### Author contributions

**Project concept and design:** M. Ibrahim, M.K. Simic, E. Hernando, and I. Osman.

**Clinical case review, pathology evaluation, and selection of melanoma tissue specimens:** G. Jour, E.C. Bayraktar, S. Qiu, Z. Radic, A. Dutt, N. Fabbri, E.B. Friedman, R.L. Shapiro and I. Osman.

**Experiments execution and acquisition of data:** M. Ibrahim, M.K. Simic, D. Annuar, I. Illa-Bochaca, S. Qiu, Z. Radic, and A. Dutt.

**Data analysis and interpretation, figure preparation:** M. Ibrahim, M.K. Simic, D. Annuar, I. Illa-Bochaca, G. Jour, E.C. Bayraktar, M. Schober, K.V. Ruggles, E. Hernando and I. Osman.

**Writing, reviewing, and/or revising the manuscript:** M. Ibrahim, M.K. Simic, D. Annuar, and E. Hernando.

All authors reviewed the manuscript and gave final approval for publication.

## Acknowledgements

We thank Dr. Lionel Larue (Institut Curie, France) for providing the MaNRAS-1014 cells and Dr. Neta Erez (Tel Aviv University, Israel) for providing the RMS cells. We also thank the members of the Genomics Technology Center, for conducting the sequencing; the Preclinical Imaging Core particularly Mr. Orlando Aristizabal; the Experimental Pathology Core (RRID:SCR_017928), including Director Dr. Cynthia Loomis, Ms. Shanmugapriya (Priya) Selvaraj for the spatial transcriptomics experiments, and Mr. Gyles Ward for optimization of the Opal panel; and the Flow Cytometry core.

---

**Figure S1.**
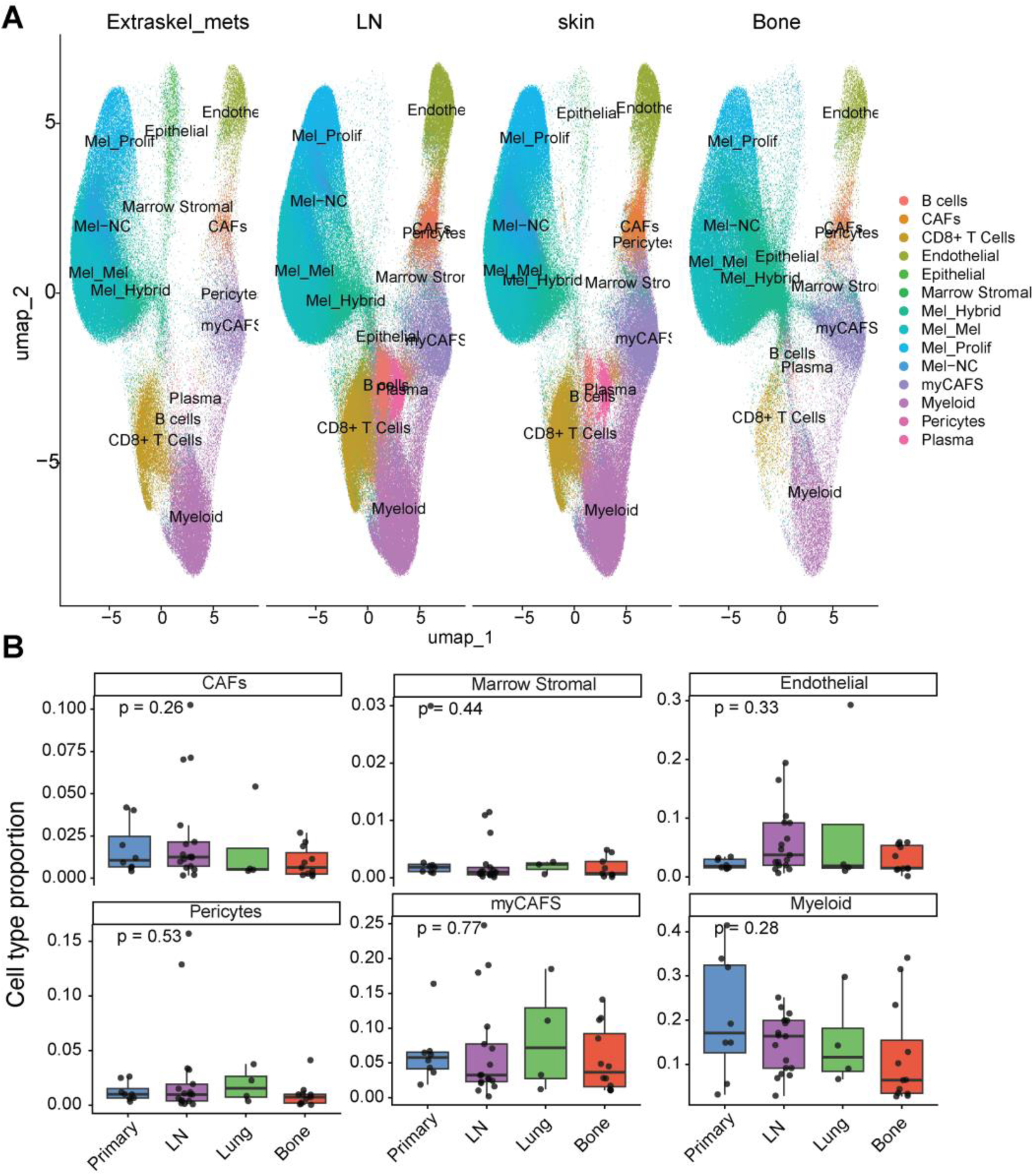
Melanoma exhibits site-specific cellular composition. **(A)** UMAP plot of lineage subtypes identified in the Xenium dataset split by site. **(B)** Box plots with individual data points showing the proportion of each cell subtype among the total number of cells in primary melanoma and LN, lung and bone metastases. P-values were calculated using Kruskal-Wallis test.

**Figure S2.**
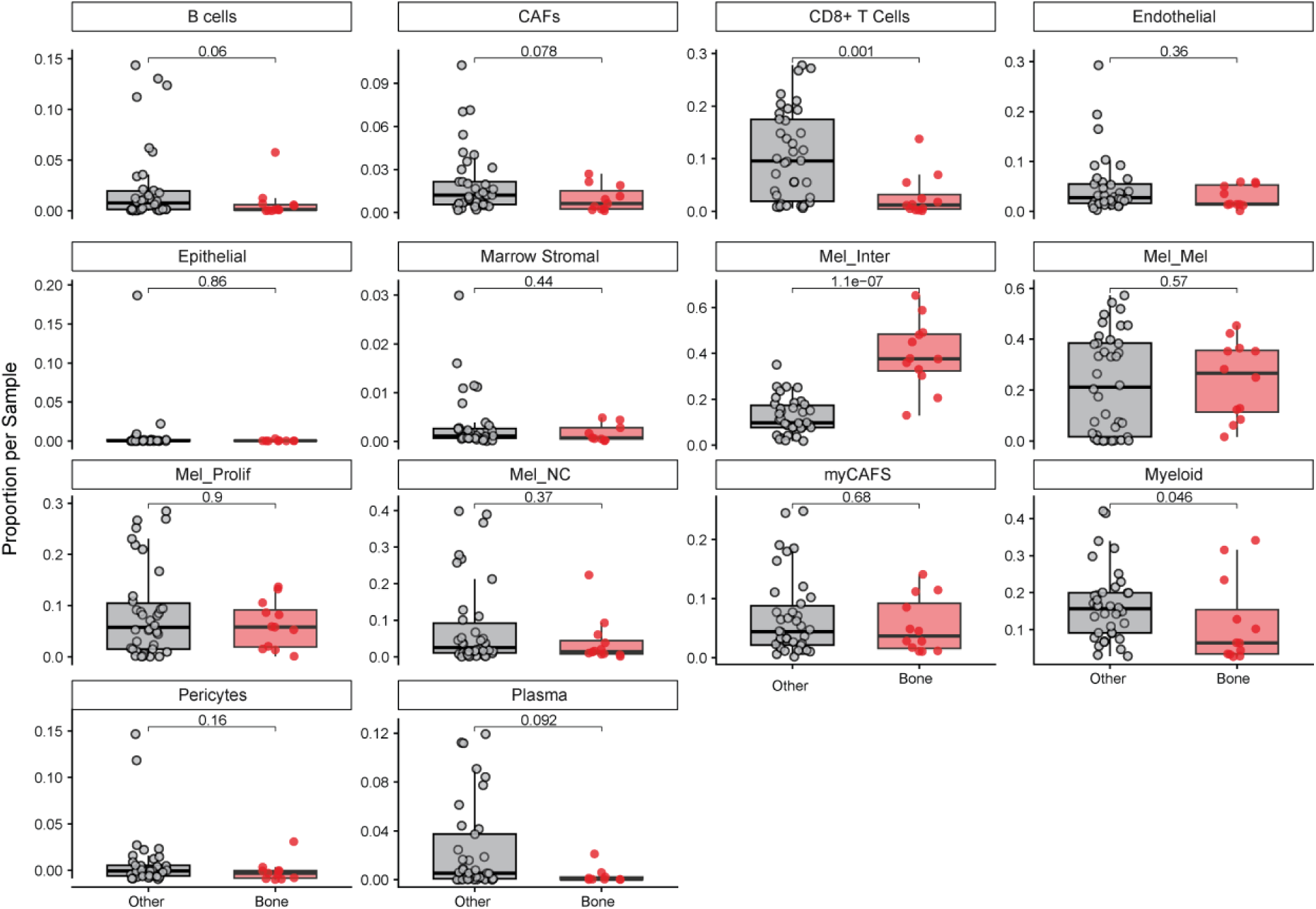
Bone metastases are characterized by an immune-deprived microenvironment. Bar plots with individual data points showing the proportion of each cell subtype among total cells per patient in BoMets compared with other metastatic sites. P-values were calculated using the Wilcoxon test.

**Figure S3.**
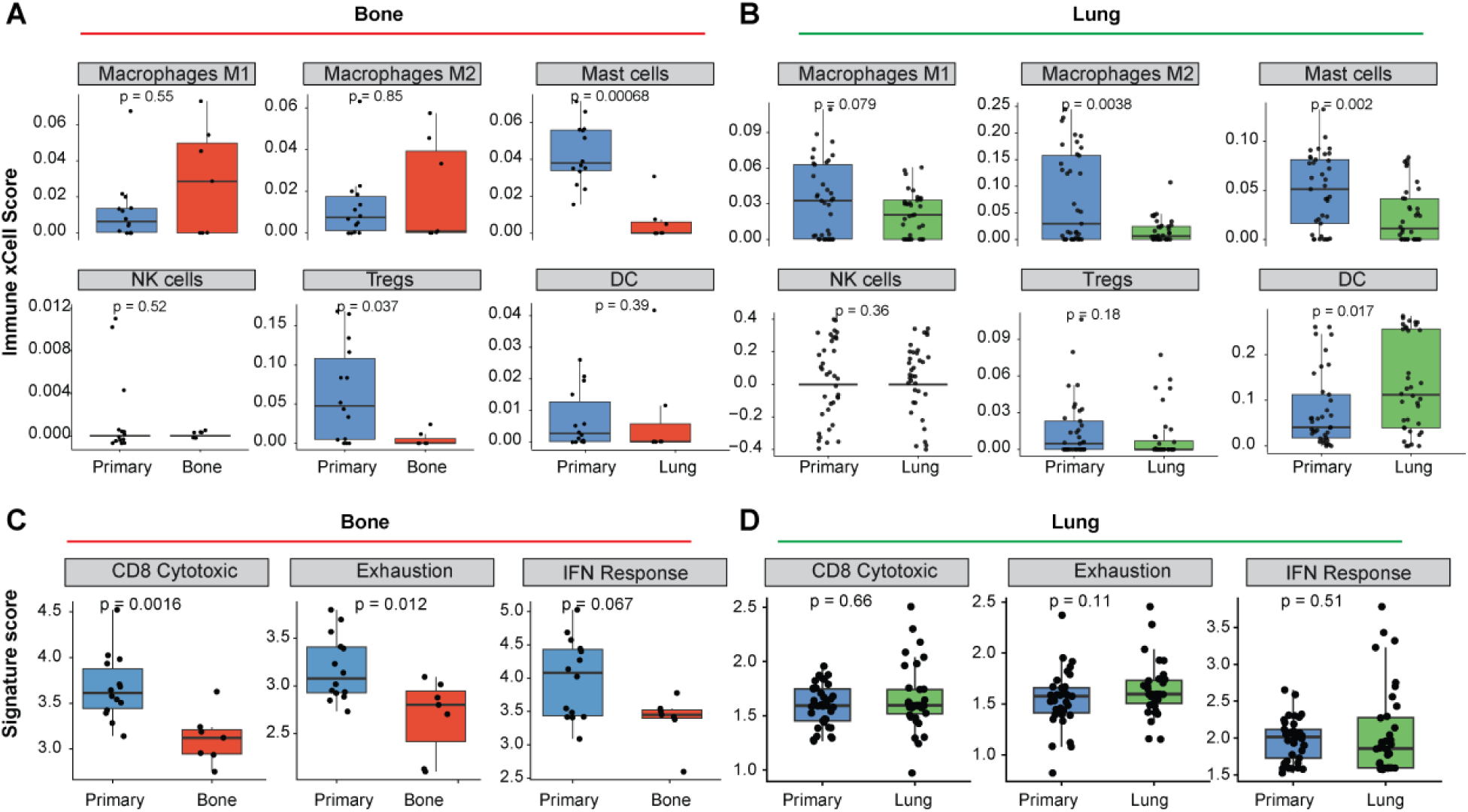
Bone metastases are characterized by an immune deprived microenvironment relative to lung metastases. (A-D) Bar plots with individual data points showing the GeoMx-derived immune microenvironment, as delineated by xCell (A, B) or immune signature scores based on gene expression (C, D) in BoMets compared to matched primary tumors (A, C) or in lung metastases compared to matched primary tumors (B, D). P-values were calculated using a Wilcoxon test.

**Figure S4.**
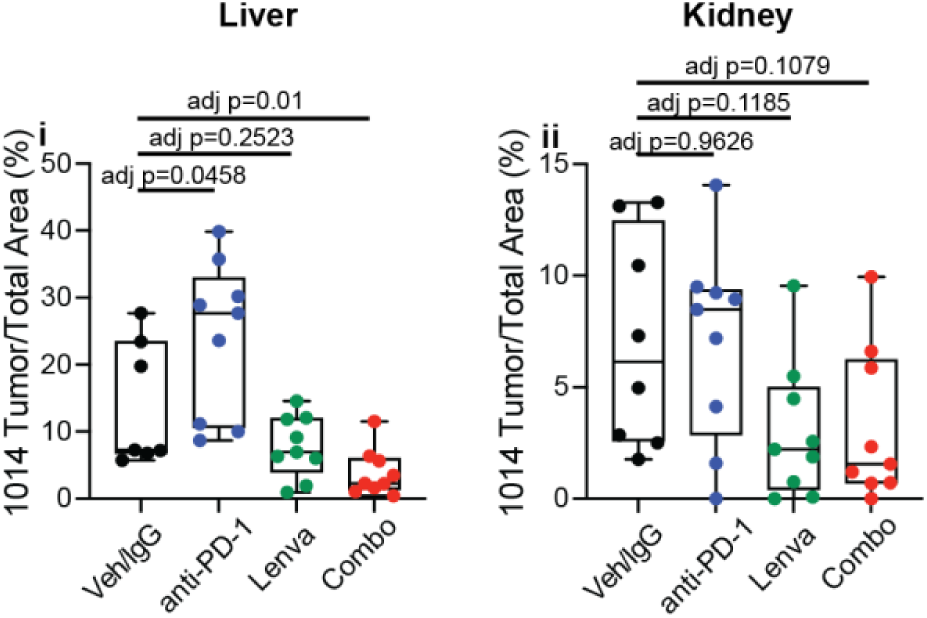
Anti-PD-1 and lenvatinib combination has limited effect on liver and kidney metastasis in 1014-bearing mice. Quantification of tumor burden in liver (i) and kidney (ii) of 1014-bearing mice.

**Figure S5.**
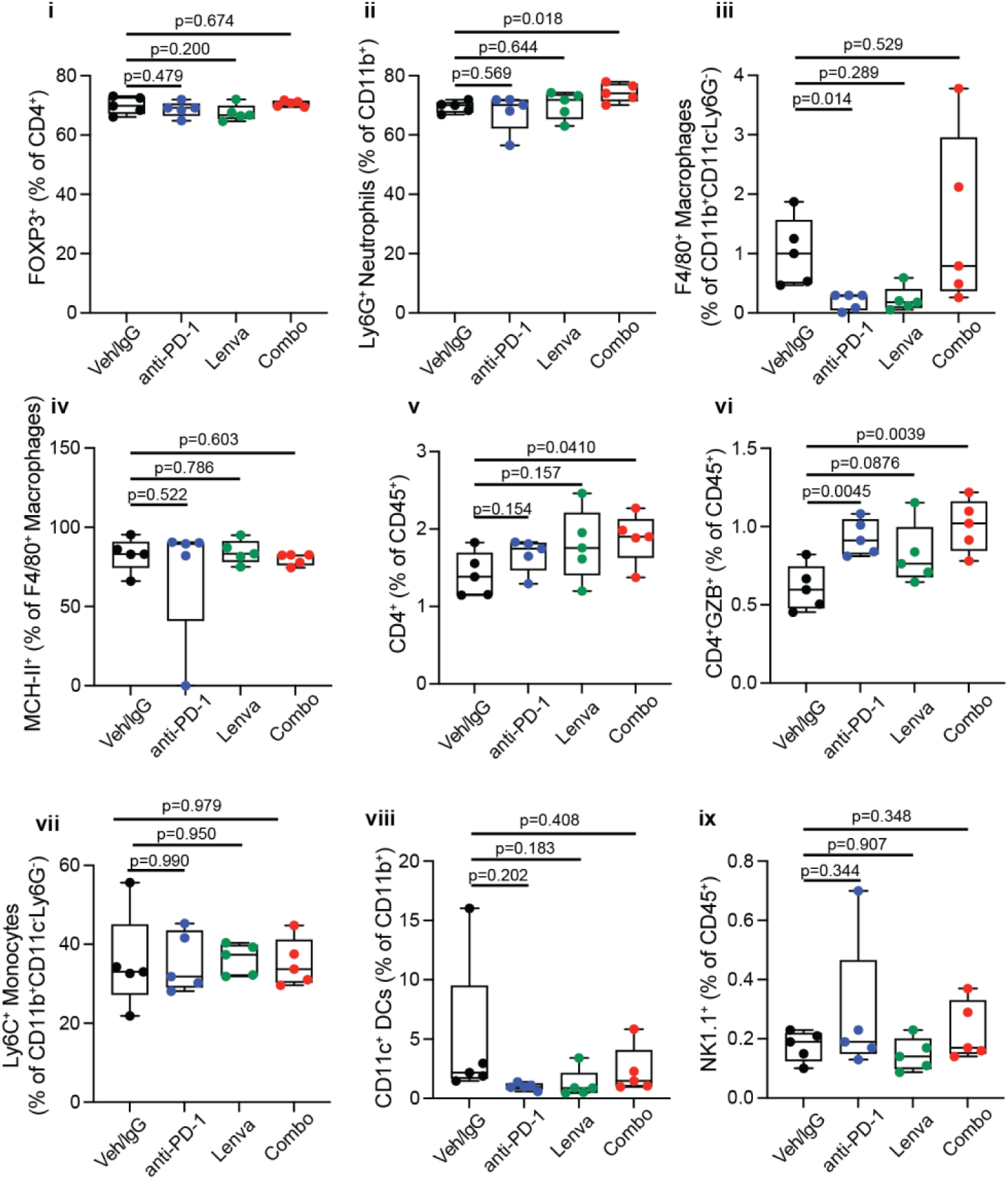
FACS analysis of T cell and myeloid immune compartments in bone marrow of RMS-bearing mice.

